# Genomint-GKG Fungus Edition: an integrative omics system built on a GFA Knowledge Graph to explore the diversity of whole annotated pangenomes

**DOI:** 10.64898/2026.12.15.774339

**Authors:** Michel Gomes, Théodore de Boisseson, Alexis Robin, Christophe Klopp, Alexandre Vaillant, Johann Confais, Mariène Wan, Nicolas Francillonne, Maxime Ryckewaert, Frédéric Breton, Maxime Mercière, Letizia Camus-Kulandaivelu, Alice Boizet, Stéphanie Bocs

## Abstract

The construction of pangenome graphs has become a common practice, yet their use in biological research remains challenging. Each physical assembly is annotated with its own coordinates, and there is no standard format for combining annotations from multiple genomes. Omics data often remains outside these graphs.

In the context of pathogenic fungus *Ganoderma boninense*, the causative agent of basal stem rot of oil palm in Asia, new genomic and transcriptomic data, combined with publicly available data, required the development of new tools. We present the GFA Knowledge Graph (GKG, Neo4j), a multi-omic knowledge graph built on a pangenome variation graph, and Genomint (https://genomint.southgreen.fr), an information system (Python, React) designed for exploring the GKG.

Annotations for each assembly are mapped onto the segments of the graph that they cover. Each object retains its original coordinates and is assigned an absolute coordinate, common to all haplotypes on a chromosome. This allows genes from several isolates to be viewed at the same locus. Afterward, one can return to the chromosome.

Snarl alleles called from the variation graph, variants called against a reference genome, annotation, comparative genomics, transposable elements, and expression data are organized into modules, with each node label referring to an ontological term.

Genomint-GKG provides access to the database in read-only mode through three interfaces: a filter-based explorer, a Cypher query editor, and a conversational assistant. All interfaces follow the same control path.

The GSP-GKG instance (Ganoderma Super-Pangenome GKG) combines seven Ganoderma isolates across ten assemblies, comprising 30.1 million nodes and 204.9 million relationships. We tested it on the laccase genomic island because it contains a candidate gene for pathogenicity identified in the G. boninense NJ3 isolate.

Cypher queries identified the pan-region of the island, the gene within the laccase family, its pangene, and its expression. The pan-region and the pangene are classified as either shell or core types, depending on the pangenomic partition level, specifically sample or pathogenicity groups, respectively.

Laccase (six genes in the pangene of the 10 assemblies) is present in both *G. boninense* isolates and in the non-pathogenic *G. sinense* isolate. However, differential expression under growth conditions in presence of oil palm sawdust, was observed from the 5th day onwards only in G. boninense isolate NJ3. This gene family is present in all seven isolates, with G. sinense carrying it at the same locus. The pathogen may carry a specific allelic form, with variations across the five assemblies, possibly linked to aggressiveness.

The AI assistant identifies the candidate laccase when the question specifies where the annotation is located. Each response can be verified with the displayed query. Thus, the new Genomint-GSP-GKG tools offer a glimpse of the significant benefits of an integrated pangenomic approach compared to one based on a reference genome, without replacing the information systems using the latter approach, as these are complementary tools.

## Introduction

### Contributions, limitations and challenges of pangenome graphs

The term pangenomic was first used in 2005 to describe the genomic analysis of multiple pathogenic isolates of a bacterial species (Tettelin et al. 2005). Pangenomics involves studying the diversity of a population of biological interest at the whole-genome level. While there are several ways to represent pangenomes, variation graphs (or nucleotide sequence graphs) are attracting growing interest among users. Indeed, they enable the joint modelling of multiple genomes or haplotypes without loss of information or bias associated with a single reference genome (Garrison et al. 2018; Hickey et al. 2024). Methods for constructing variation graphs operate on a chromosome-by-chromosome basis, requiring each individual to have the same number of chromosomes; some, such as PGGB, do not use any reference genome (Garrison et al. 2024). PGGB produces graphs in GFA 1.0 (Graphical Fragment Assembly) format, and other tools, such as ODGI (Guarracino et al. 2022), allow these to be explored via the command line. This format is a text-based (tab-delimited) standard used in bioinformatics to represent pangenome graphs using:

- nodes (S, segments), representing non-overlapping DNA sequence fragments;
- edges (L, links), describing directed transitions (+ for the sense strand, - for the antisense strand) between two consecutive segments, enabling the representation of bifurcations (variation bubbles, inversions, etc.);
- paths (P), representing complete genomes, chromosomes or haplotypes as an ordered and directed list of segments traversed in the graph (often named according to the PanSN-spec convention: sample#haplotype#contig) (Garrison 2022);
- header (H) defining the file’s global metadata, including the format version.

The pangenomic approach based on variation graphs has only been made possible by the advent of third-generation sequencing technologies, which allow, for a given individual, the assembly of chromosomal sequences telomere-to-telomere and the resolution of haplotypes. The limiting factor in whole-genome analysis is now the exploitation of these variation graphs. According to a recent review (Bocs et al. 2026), although the construction of these graphs has become commonplace even for complex genomes, their exploitation remains difficult due to a lack of suitable tools. Structural gene annotation in pangenome graphs usually involves projecting linear annotations, with no standard format or tool for merging annotations from multiple genomes (Bocs et al. 2026). Tools are beginning to address this shortcoming, such as GrAnnoT (Marthe et al. 2025, Marthe et al. 2026), which projects the annotation of a source genome onto the variation graph and then onto the other genomes it contains. GrAnnoT enables the generation of a presence-absence matrix for genes and the alignment of each transferred element. It has been evaluated on Asian rice pangenomes, and subsequently tested on humans and *E. coli* (Marthe et al. 2025). Omics data, such as transcriptomic reads, remain outside the graph, however. Here too, several solutions are possible, such as projection via GrAnnoT from a reference assembly or a spliced alignment using vg mpmap (Sibbesen et al. 2023), but there is no standardised procedure.

Conventional pangenome graph visualisation tools such as Bandage or Sequence Tube Map allow variations to be represented from a distant or close perspective, respectively (Eizenga et al. 2020), while SaVanache presents them relative to an interchangeable pivot genome (Mohamed et al. 2026). PanTools (Jonkheer et al. 2022) manages annotated pangenomes as a NoSQL database, specifically a Labeled Property Graph (Neo4j), incorporating homology groups, functional annotations and phenotypes. However, the type of pangenomic graph used is a generalised De Bruijn graph, constructed from k-mers rather than sequence fragments. PanAbyss (Graziani & Zytnicki 2026) loads a variation graph into a Neo4j database with a layer of structural gene annotation projected a posteriori. It combines this database with a backend and a web interface that allow users to manipulate and visualise, using Cytoscape, the annotated variation graph, as well as to search for shared regions among a group of individuals. The authors note that their model is limited to the variation graph and structural annotation, but that it could be extended to RNA sequencing (RNA-seq) data or the annotation of transposable elements.

However, a more detailed analysis of genes of interest, as carried out in genetic studies, goes beyond the simple exploration of structural variation and requires the identification of the various existing alleles, the quantification of expression levels across different haplotypes, the determination of their membership of any co-expression modules (gene regulatory networks), and the identification of transposable elements in the vicinity of the gene. This information is obtained using different tools that operate on files and systems with their own units, making it laborious to link this information together at a given locus and for each assembly.

### Genomic portals and knowledge graphs

Linking different types of data around a single gene is a well-known problem in genomics, one that predates pangenome graphs. The Chado relational database schema addresses this through a modular organisation (Mungall & Emmert 2007). Chado serves as the basis for genomic portals built with Tripal (Ficklin et al. 2011), such as the earlier version of the Banana Genome Hub on the South Green platform, where this database is also read by the GBrowse genome browser (Droc et al. 2013). All objects within a genome, such as sequences, genes, transcripts, exons or transposable elements, are described within a single ‘feature’ table. Just like the GFF3 format (General Feature Format, version 3), used to load a Chado database, the feature types follow the Sequence Ontology (Eilbeck et al. 2005), to which additional properties are added.

Chado positions these objects within an interbase coordinate system (Mungall & Emmert 2007). This system does not number nucleotides, as the GFF3 and VCF (Variant Call Format) formats do, but rather the spaces separating them, starting at 0 before the first nucleotide. An interval is semi-open, denoted [start, end[: its length is the difference end − start; two adjacent objects share the same endpoint; and a site of length zero, such as an insertion point, is denoted by a single coordinate (start = end). The database stores these coordinates, and export or display tools add 1 to the start to convert back to physical positions. The BED (Browser Extensible Data) format also follows the interbase convention.

Other systems manage gene-associated information using knowledge graphs, such as KnetMiner (Hassani-Pak et al. 2021), which uses Neo4j and a schema inspired by the Ondex ontology to link genes, phenotypes and the literature within a graph that can be queried by keywords, regions or association peaks. BioCypher (Lobentanzer et al. 2023) also uses ontology-based typing (Biolink Model) in a Neo4j database with standardised ‘feature’ identifiers. With the increasing volume of data, both approaches, variation graphs and genomic systems, are converging towards the use of NoSQL databases, specifically Neo4j. It is flexible for modelling and performs well when managing massive datasets, but has the drawback, in its free version, of allowing only a single database instance per Neo4j service.

Bocs et al. (2026) call for the development of knowledge-based systems (KBS) coupled with a variation graph, which would be queryable via high-level queries and interoperable with other resources such as (pan)genomic and population genomic systems. For example, a VCF export could enable migration to Gigwa (Sempéré et al. 2019), a recognised system for managing large genotyping matrices using a MongoDB NoSQL database. Combining a NoSQL-type knowledge base with a pangenome graph would offer several advantages. The first relates to the management of haplotypes carried by a single individual. To preserve this haplotype information, the model treats it as a separate piece of data. The panel is queried in exactly the same way, regardless of the number of haplotypes in each isolate (Garrison 2022). The second advantage relates to annotations, which become full-fledged nodes in the knowledge graph, assigned a type and linked to the segment nodes they cover, rather than being merely a property of those segments. We also plan to test the value of a conversational assistant directly connected to the database, enabling queries in natural language without prior knowledge of the schema.

### Biological application example

The application framework used for the developments described below concerns basal stem rot disease (BSR), the main disease affecting oil palm in Southeast Asia, caused by a hemibiotrophic soil-dwelling basidiomycete named *Ganoderma boninense*. BSR is characterised by the degradation of the woody tissues at the base of the stipe, resulting in the formation of a cavity. Although the pathogen may occur in either a monokaryotic or dikaryotic stage, only the dikaryotic stage of the fungal isolates is known to be pathogenic, and the molecular mechanisms underlying pathogenicity, as well as those involved in the variability of aggressiveness, are still poorly understood. Early diagnosis of the disease for the selection of partially resistant material (Breton et al. 2006) requires the identification of the molecular determinants of pathogenicity, and therefore the comparison of isolates. Breton et al. (2006) thus demonstrated a strong and significant correlation between the *in vitro* laccase enzyme activity (Enzyme Commission number, EC:1.10.3.2) of *G. boninense isolates* and their aggressiveness, as measured in the nursery, towards oil palm (*Elaeis guineensis*). Laccase activity is indeed involved in the degradation of the oil palm stem lignins.

A candidate region for the aggressiveness described by Camus-Kulandaivelu et al. (2026) on the purged assembly of the genome of the dikaryotic isolate NJ3 was selected to illustrate the exploration of a region of interest within a pangenomic context. This region, described as a GBNJ3R1_CTG030PI020 pathogenicity island, which contains the GBNJ3R1_CTG030G00750 gene coding for a laccase, will hereafter be termed the “laccase island”. The use case combines a super-pangenome study of *Ganoderma species* (GSP) from diverse origins and pathogenicity statuses with a comparative transcriptomic study of two *G. boninense isolates*. It brings together seven isolates from six *Ganoderma species*, including two *G. boninense isolates*, haplotype-resolved, and five other species that are not pathogenic to oil palm, with a single assembly per genome. The genomes of these five species are publicly available: *G. lucidum* (Chen et al. 2012), *G. sinense* (Zhu et al. 2015), *G. leucocontextum* (Sun et al. 2022), *G. lingzhi* (Wang et al. 2024) and *G. resinaceum*, assembled by the Darwin Tree of Life project with no associated paper.

### Objectives

Consequently, to continue the study of the mechanisms of pathogenicity of *G. boninense*, we produced new datasets: third-generation assemblies (haplotype-resolved chromosomes) and a transcriptomic experiment from 2018 (deposited with this article). By aggregating these datasets with publicly available data (including a 2015 transcriptomic study), we have created a coherent genomic and transcriptomic collection (without adding transcriptomic data for the publicly available species). To facilitate use of these data, we developed new tools based on modern technologies (graph databases, web applications, generative artificial intelligence) to explore omic diversity in detail, with a view to identifying candidates (regions, alleles, expression) characteristic of traits or groups. We present the generic, modular and standardised GFA Knowledge Graph (GKG), a knowledge graph model for annotated pangenomes. This model is organised into modules defined by ontologies, centred around a mandatory structural core. Each haplotype is represented separately within it, meaning that the population under study may contain individuals represented by one or more haplotypes. The GKG, equipped with its projection index onto physical regions, is instantiated in a Neo4j database; in this use case, it is applied to a super-pangenome comprising eight *Ganoderma samples*, the GSP-GKG. We then present the backend (application programming interface or API, in Python) and the frontend (React) of the Genomint web application, which expose the GKG. In particular, two services within the application allow the GKG to be queried without writing queries: an explorer based on region filters, object searches and group analyses, and a conversational assistant. We then validated the resource’s functionalities (querying, exporting, visualisation) using the “laccase island”.

## Results

### Architecture of Genomint-GKG and GKG data models

#### 3-tier architecture of the Genomint-GKG information system

The architecture of the Genomint-GKG information system (IS) is structured across three levels (tiers): the database (DB), the backend and the graphical user interface (GUI) (Figure 1). The DB level comprises the Neo4j database, which hosts the GKG, and a PostgreSQL database for accounts and conversations. The backend tier comprises the two services developed for the project, ‘*back-gkg*’ and ‘*core-ai*’, which share the ‘shared’ library. The GUI is powered by the React web application.

**Figure 1.**
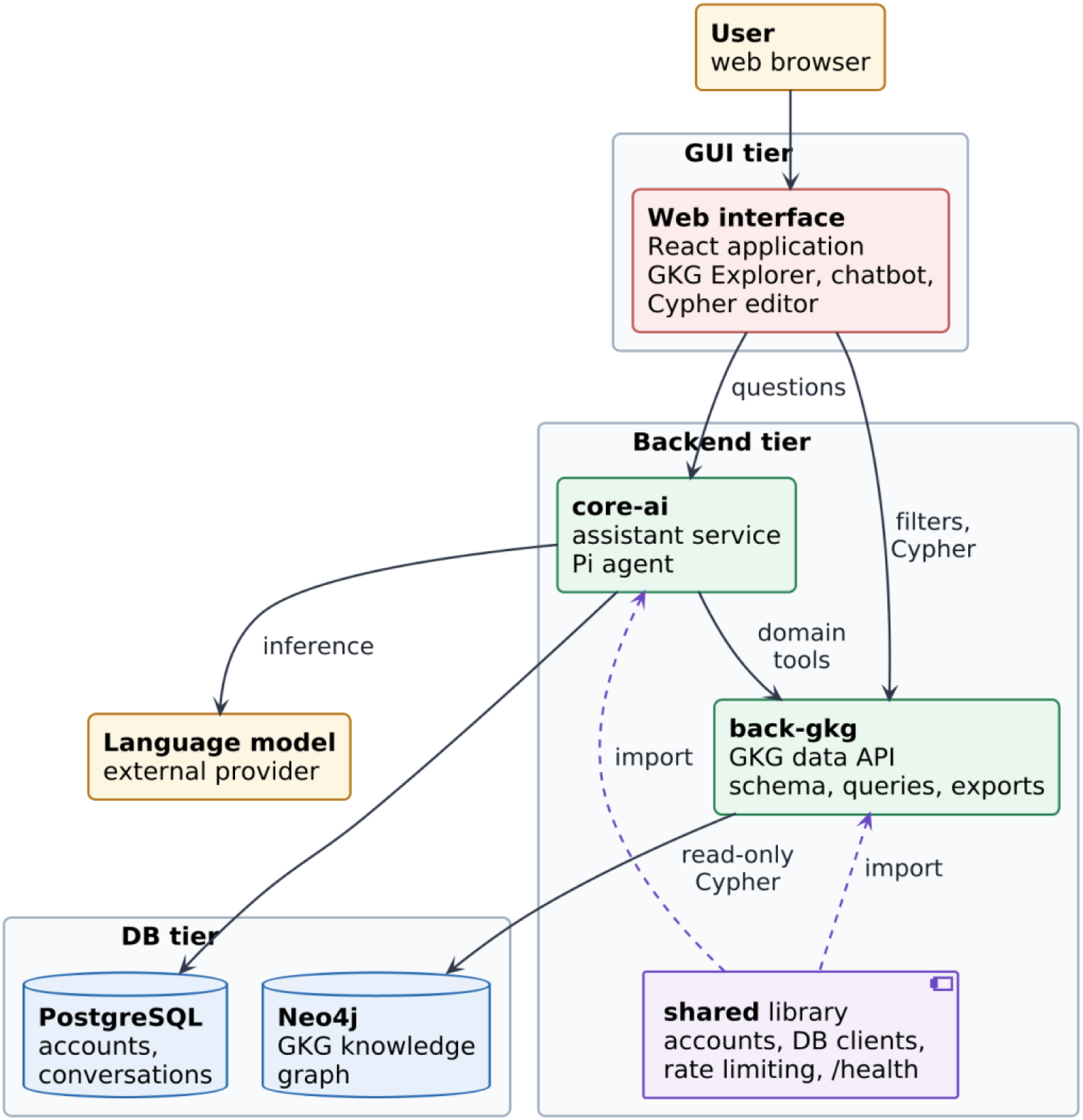
Genomint-GKG components developed for the project, organised into three layers. The React web application (GUI level) sends questions to the ‘core-ai’ service, and filters and Cypher queries to the ‘back-gkg’ *service* (backend level). Both services import the ‘shared’ library. Only ‘*back-gkg*’ connects to the GKG’s Neo4j database, in read-only mode. The ‘*core-ai*’ *service* stores accounts and conversations in PostgreSQL (DB level) and queries an external language model. The deployment is described in Figure 8.

The four components developed specifically for the project are the three backend components (‘back-gkg’, ‘core-ai’, ‘shared’) and the web interface. The others are existing building blocks.

#### Eight knowledge modules for the effective integration of omics data into the GKG

The GKG organises its node labels into biological knowledge modules. A single graph contains annotations for genes and repetitive elements, comparative genomics and the transcriptome. Non-coding RNAs (tRNA, rRNA, lncRNA) are included in the totals but are not used as indicators.

In version 4.0.1, the GSP-GKG database comprises eight modules, 31 node labels and 45 relationship types (Figure 2). Modules, nodes and properties are based on ontologies and a controlled vocabulary, with the exception of the ‘meta’ module, which is used for the system’s operation. The content of each module and the four relationship types used (composition, association, measurement and anchoring) are described in Supplementary Text 1.8. The model developed is extensible. A module can be added without affecting the core or the other modules. It is simply a matter of declaring it in the schema and in the metanode, then adding the step that constructs it to the workflow.

**Figure 2.**
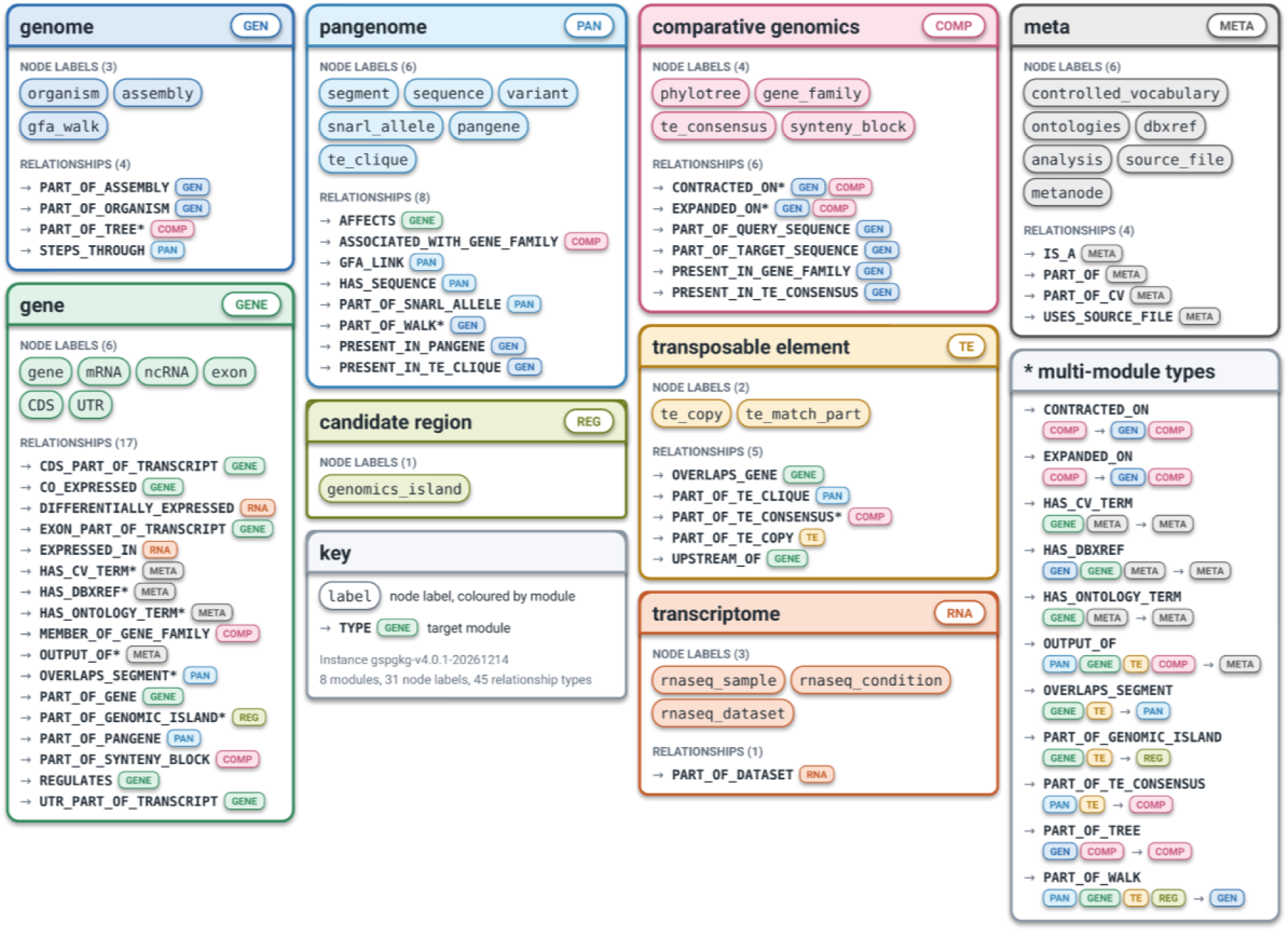
Diagram of the GSP-GKG, instance gspgkg-v4.0.1-20261214. Node labels (31) and relationship types (45) in each of the eight modules. Each relationship type is listed in the module containing most of its sources, followed by the label of the target module. An asterisk indicates a type that links several modules, as detailed in the ‘multi-module types’ map.

The application is aware of the database’s contents via the ‘meta’ module’s metanode. For each node label, a card stored in the database specifies its knowledge module, the version of the pipeline that produced it, and its ontology term. Genomint-GKG reads these cards and thus adapts to the database’s content without any modification to its code. The fields of the metanode and the way in which the explorer combines them with the database are detailed in Supplementary Text 1.9.

### Projection of the physical annotation onto the variation graph

A structural annotation is generated for each assembly, within its own coordinate system. The variation graph contains only segments and the paths connecting them. To access genes located at the same locus across multiple isolates, the GKG assigns each annotated object a position within a coordinate system common to all haplotypes. The position of a gene is not recalculated from the graph; its physical annotation is projected onto it as it stands, and the gene remains linked to the tool that predicted it. The term “annotated graph” is a misnomer, as these are annotations projected onto a graph.

We perform the projection in three stages (Figure 3). First, each assembly retains the physical coordinates of its genes, as declared in its GFF3 file (Figure 3A). We then assign each segment of every pangenomic chromosome an absolute coordinate by traversing the segments in the order of the graph along an absolute axis common to all haplotypes of the chromosome (Figure 3B). Finally, a sorted interval index, constructed for each chromosome by the GKG pipeline, identifies the segments covered by each annotated object (Figure 3C). The calculation is detailed in the Materials and methods section.

**Figure 3.**
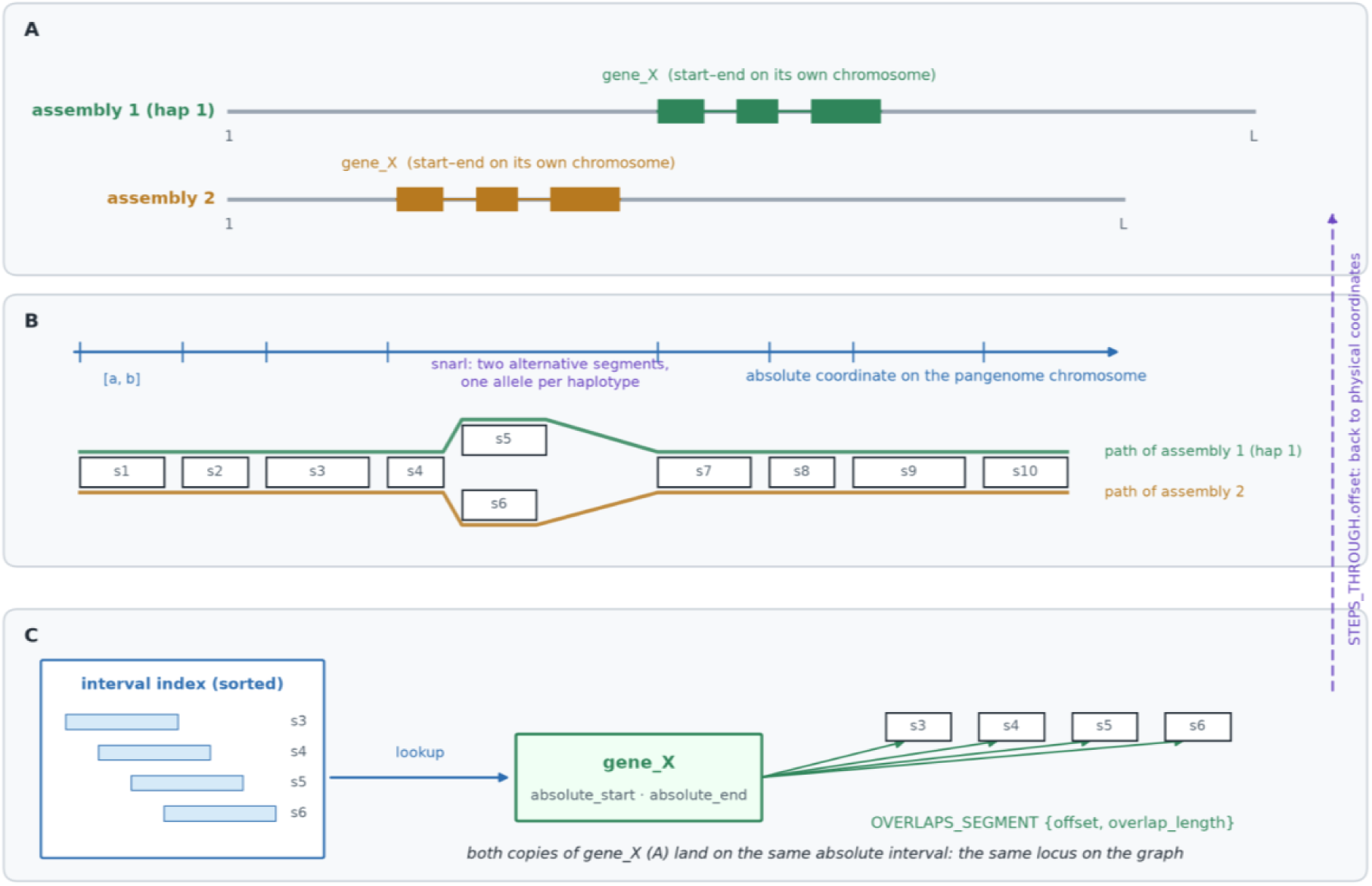
Projection of linear annotations onto the variation graph using an interval index. (**A**) Each assembly retains the physical coordinates of its genes. (**B**) The segments, ordered along the assembly paths, are assigned an absolute coordinate common to all haplotypes of the pangenomic chromosome. (**C**) A sorted interval index, constructed by the GKG pipeline, identifies the segments covered by each annotated object. The object contains ‘absolute_start’ and ‘absolute_end’, and is linked to its segments via ‘OVERLAPS_SEGMENT’, which contains ‘offset’ and ‘overlap_length’. The ‘offset’ property of ‘STEPS_THROUGH’ allows one to revert to the physical coordinates.

Each object is positioned in two coordinate systems: those of its original assembly and those of the common reference frame (graph linearisation), denoted ‘absolute_start’ and ‘absolute_end’ (node labels listed in Materials and methods, Calculation of absolute coordinates and projection indexes). Any comparison between isolates is based on these absolute coordinates. The ‘*back-gkg*’ *service* converts the coordinates in both directions. In the use case, a single query thus provides the position of the six genes of the laccase pangene on their assembly and on the absolute axis (it is also possible to use a threshold percentage of segments fully shared with the projection region, to exclude paralogous regions).

### One service for data, one service for the assistant

The backend layer comprises two independent services. The first, ‘back-gkg*’*, exposes the GKG API. It discovers the schema, executes queries, performs counts, calculates pangenomic properties, such as the pangenomic partition of a gene, and generates exports. The second, ‘*core-ai*’, hosts the chatbot responsible for translating questions asked in natural language into Cypher queries.

#### Choice of service separation in the design of Genomint-GKG

*The* ‘back-gkg’ and ‘*core-ai*’ *services* are deployed and secured separately. Only ‘*back-gkg*’ connects to the GKG’s Neo4j database (Figure 4), which exposes the chatbot without giving it direct access to the graph. Both services share the ‘*shared*’ *library*, which verifies accounts, manages database connections and caps the number of requests per user.

**Figure 4.**
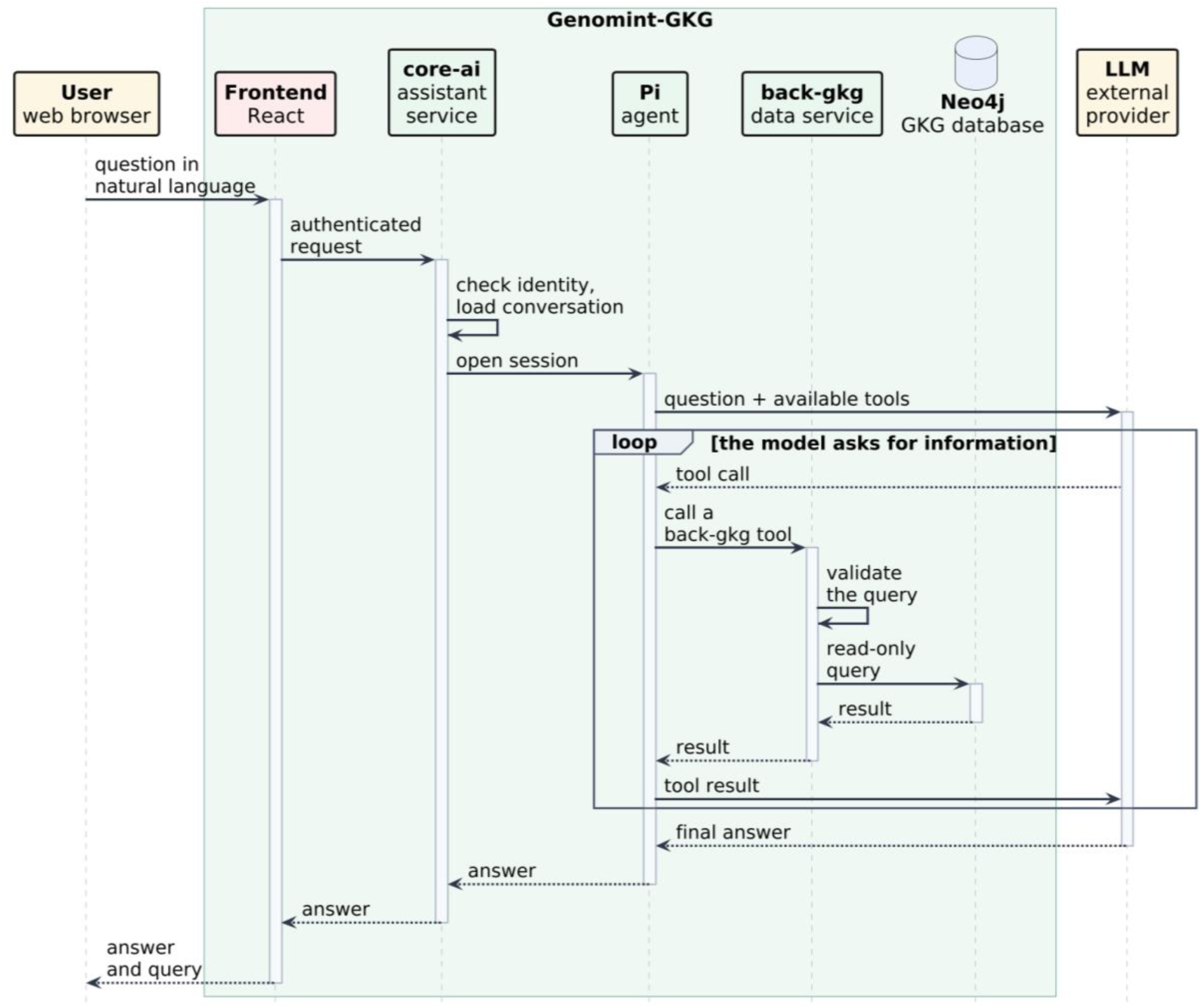
The journey of a question asked in natural language, from the user interface to the graph database. Sequence diagram: the user asks their question via the interface. The ‘core-ai*’ service* verifies the user’s identity, loads the conversation and initiates a session with the Pi agent (pi-coding-agent 1.7.0). Pi submits the question to the language model, which is external to the system. Whenever the model requests information, Pi calls ‘back-gkg’. This validates the request before passing it to the database for reading, then returns the result to the model. The ‘loop’ frame (in Unified Modeling Language, UML) encloses this cycle, which is repeated as many times as necessary to formulate a response. The final response is then passed back down to the user, along with the query that generated it. Solid lines represent calls and dotted lines returns. Only ‘back-gkg*’* establishes a connection to the database. The query generated by the assistant therefore follows the same controlled path as a query written by a user.

The provider (OpenRouter by default, OpenAI or Azure) and the language model (mistral-small by default) are settings selected in the ‘core-ai’ configuration. The model used for this use case is shown in Table 1.

**Table 1.** Tabs in the gene visualisation panel in the GKG Explorer.

| **Tab** | **Content** |
|---|---|
| ‘Details’ | Gene card: annotations and genomic context |
| ‘Genome browser’ | JBrowse view of the assembly, centred on the gene |
| ‘Pangene’ | pangene and the position of its genes on each assembly |
| ‘Gene families’ | presence and number of copies of the gene family; gene tree alongside the species tree |
| ‘Variation tube map’, ‘Variation graph’ | variation graph around the gene |
| ‘Gene variants’ | sites of the gene and paths carrying each allele |
| ‘Island’, ‘Synteny’ | candidate region and synteny block containing the gene |
| ‘Methylation’, ‘Expression’, ‘GRN’ (gene regulatory network) | Methylation, expression, gene regulatory and co-expression networks |

Each tab indicates when data are missing for the selected gene.

#### Security and read-only execution path

As Cypher queries written by the end user or the chatbot can read the database as well as modify or delete its components, we must validate them before execution. We have therefore implemented a procedure comprising three successive safeguards to ensure the integrity of the database (Supplementary Text 1.10 and Supplementary Figure 1.8). A controller located in ‘back-gkg*’* analyses the structure of the query and authorises a closed list of read-only functions. Secondly, the connection used by ‘back-gkg*’* is configured to allow read-only access. Finally, the database account has read-only rights, even in administrator mode. To prevent the execution of extremely time-consuming and/or resource-intensive queries, we have added time and volume limits, the details of which are given in Supplementary Text 1.10.

### A web interface for querying the GKG in three different ways

The Genomint-GKG web application, which forms the tool’s GUI, must be accessible to all types of users, whether or not they are experts in the database schema and the Cypher language. It therefore provides access to the knowledge modules via three methods, all of which follow the same control flow: selecting filters in the explorer, asking a question in natural language to the chatbot, or writing a Cypher query.

The GKG Explorer allows users to build a query by selecting successive filters, then to visualise the results in four synchronised views, without writing a Cypher query. Detailed information on this visualisation is provided in Supplementary Text 1.10.

The GKG chatbot translates a question asked in natural language into a Cypher query. This query is evaluated and executed in read-only mode, as if the user had written it themselves. The dialogue flow between the agent, the language model and the tools called upon is shown in Figure 4 and described in detail in Supplementary Text 1.10.

The query written by the Pi agent remains in the history. It can be copied, checked, and re-executed, making the steps leading to a response reproducible.

The GKG query editor ensures that every query complies with the FAIR principles (Findable, Accessible, Interoperable, Reusable; Wilkinson et al. 2016). A saved query can be retrieved by its name and may be cited in a paper. It is accessible to any user of the instance. The names suggested by the autocomplete feature are derived from the metanode and are anchored to ontologies to ensure their interoperability. The history function allows the query to be re-run exactly as it was on a dated and archived release.

However, a valid name does not guarantee that the result will match expectations. Confusing ‘start’, (the position of a variant on the chromosome of the reference assembly) with ‘absolute_start’ (its position on the absolute axis of the pangenome) does not trigger an error. The query then returns a response, but not for the requested region.

### Use case: the laccase island in pathogenic and non-pathogenic isolates

#### Locating the original laccase island on the new assembly

The panel comprises two pathogenic oil palm isolates, NJ3 and GI3 (*G. boninense*), and five isolates of *Ganoderma species* not known to be pathogenic (Supplementary Text 1.13). The aim is to identify what distinguishes the former from the latter, within a region already associated with pathogenicity. The GSP-GKG contains the purged assembly from the previous study (Camus-Kulandaivelu et al. 2026), GBNJ3R1_1, anchored to the chromosomes of GBNJ3R2_1 using RagTag (Alonge et al. 2022), and the two haplotypes from the newly annotated assemblies of NJ3 and GI3 (Materials and methods, Panel, public accessions and repositories).

This use case follows on from the study by Camus-Kulandaivelu et al. (2026), on the NJ3 pathogenicity genomic island carrying the laccase, GBNJ3R1_CTG030G00750. In the GKG Explorer, the search filter uses this identifier and, via the pangene PG005610, identifies the same laccase on the GBNJ3R2 haplotype 1 (Supplementary Text 1.15). This is the GBNJ3R2_1_chr5g001160 gene, located within the genomic island GBNJ3R2_1_chr5_PI_439121_501270.

The study window, 100 kb long, ranges from 420,001 to 520,000 bp on chromosome 5 of the GBNJ3R2_1 assembly. It is centred on the island, which ranges from 439,121 to 501,270 bp and measures 62.15 kb.

#### The laccase island in GKG Explorer

##### Filtering and counting

In the ‘Filters’ tab, first select the projection assembly using the ‘Change’ button, in this case GBNJ3R2#1, then select the chromosome, chr5, and the window boundaries in ‘Position (bp)’, from 420,001 to 520,000. **The ‘Included’** mode retains only objects entirely contained within the window; **‘Intersect’**, selected here, also retains those that overlap it. The **‘Objects of the window’** toggle selects what the window retains. **‘**All**’**, selected here, retains all objects within the absolute window, including the sequences of other haplotypes that do not align with the reference. **‘**Shared segments**’** retains an object only if a minimum proportion of its length, 50**%** by default, lies within the segments traversed by the projection haplotype. The **‘**Apply filters**’** button initiates the selection. The same setting can be applied in one go by pasting the region into the **‘**Paste region**’** field, in the format GBNJ3R2#1#chr5:420001-520000: the application fills in the assembly, the chromosome and the boundaries. The graph displays the node labels of the selection along with their counts. The window is converted to absolute coordinates of the pangenome, so that the selection brings together the objects from the ten assemblies located at these positions: 56,731 sequence segments from the variation graph (40,581 shell segments with a cumulative size of 259,228 bp in the graph and 16,150 cloud segments with a cumulative size of 788,497 bp in the pangenomic partition at the **‘**sample**’** level; no segments are core), 21,069 snarl sites (of which 4,905 fall within the physical region GBNJ3R2#1#chr5:420001-520000), 7,528 variants (identified by paftools independently of the graph and then projected onto it), 506 genes representing 335 pangenes, grouped into 131 gene families, 658 transposable element copies, linked to 105 TE consensus and 235 TE cliques. The **‘**genomics_island**’** node label comprises 17 candidate regions, spread across the ten assemblies; on GBNJ3R2#1, only the laccase region falls within the window.

Within this region, 51% of the snarl alleles (2,489 out of 4,905) have no equivalent among the variants identified using paftools on the reference genome, whereas only 9% of the variants (262 out of 3,059) are detected solely by paftools. The advantage of the variation graph approach over the reference genome approach is greatest for multiple nucleotide polymorphisms (MNP; 67% detected only by the graph) and structural variants (SV; 76%); for insertion–deletions (indels), only 5% of alleles correspond exactly to a paftools variant. In addition, there are 241 insertions absent from the reference, which can only be represented by the graph (Supplementary Text 1.16).

##### Select the gene

Clicking on the ‘gene’ node opens the table of 506 genes, unfiltered. The GBNJ3R2_1_chr5g001160 laccase can be found **among** the genes from the other assemblies: in the order of the table, the six genes of the OG0000070 family appear consecutively (Figure 5). Selecting the row opens the gene visualisation panel, the tabs of which are described in Table 1.

**Figure 5.**
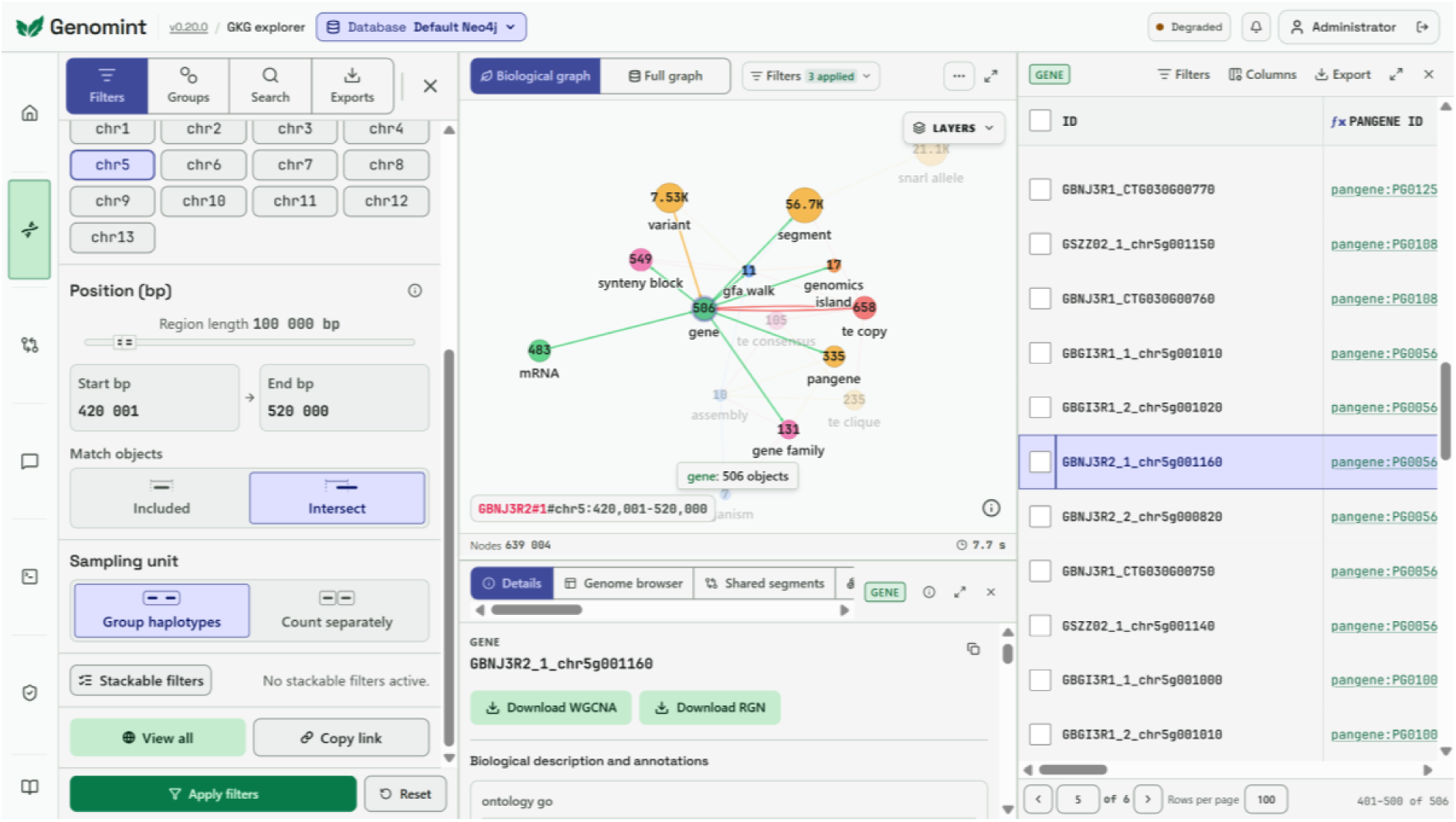
Laccase in the gene table of the window. ‘gene’ node table without filtering (506 genes, rows 401 to 500; GBNJ3R2#1 projection assembly, chromosome 5, from 420,001 to 520,000 bp, ‘Intersect’ mode), row GBNJ3R2_1_chr5g001160 selected from among the other genes; at the bottom, the gene visualisation panel with its tabs.

The pangene, the gene card, the JBrowse view, the expression data and the variation graph. From the gene card, the ‘Pangene’ tab opens PG005610 with the selected gene (Figure 6A). The view shows the six genes comprising the pangene: two on the GI3 haplotypes, one on GBNJ3R1, two on the GBNJ3R2 haplotypes and one in *G. sinense*. The other four species do not carry this pangene. The map of the selected gene shows its linear and absolute positions and its co-expression module, shown in turquoise. The gene card provides two Gene Ontology (GO) terms: Copper ion binding (GO:0005507) and Oxidoreductase activity (GO:0016491), two pieces of evidence, one CAZyme and one match with PHI-base, and the candidate type: complete primary candidate. It also provides the linear region of the gene, GBNJ3R2#1#chr5:439121-442462 on the + strand, its absolute region on the pangenome, pchr5:5249109-5253060, its pangene and its family, OG0000070.

**Figure 6.**
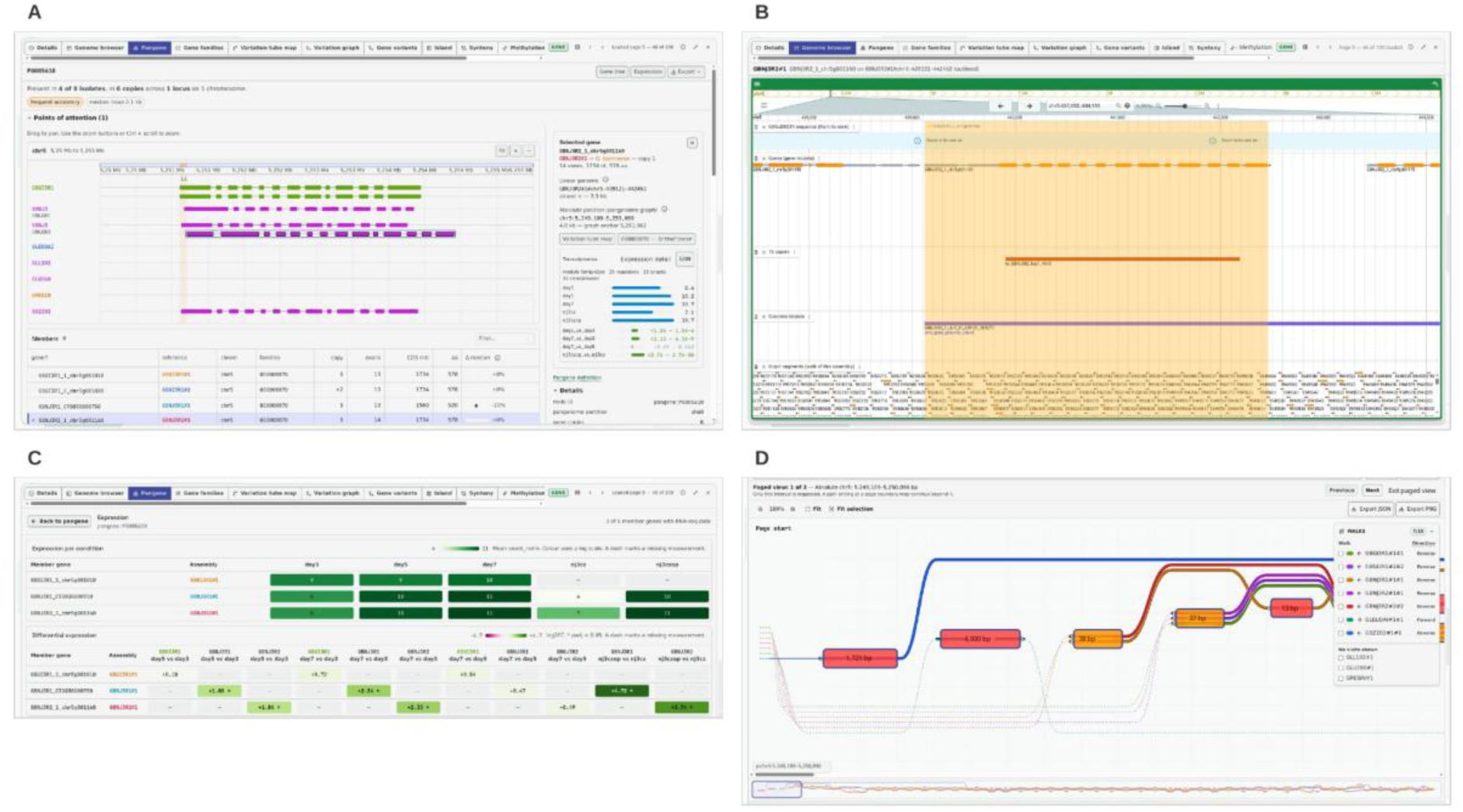
The GBNJ3R2_1_chr5g001160 laccase in the GKG Explorer. (**A**) ‘Pangene’ tab opened from the gene card: position of the six PG005610 genes on the absolute axis of chromosome 5, map of the selected gene and table of members. (**B**) ‘Genome browser’ tab: JBrowse 2 on GBNJ3R2#1#chr5:439121-442462, gene highlighted; tracks read in the GKG (sequence, genes, transposable element copies, genomic islands, graph segments). (**C**) Expression of the pangene genes: mean count_norm per condition, and log2FC of the comparisons (*: padj < 0.05). (**D**) ‘Variation tube map’, first page of the gene (from 5,249,109 to 5,250,096 on the absolute axis, 126 nodes), segments coloured according to their core, shell, or cloud partition.

The ‘Expression’ button in the ‘Pangene’ view summarises the expression of the genes within the pangene (Figure 6C). Three of the six genes have RNA-seq data. The GBNJ3R1 and GBNJ3R2 genes are induced at day 5 post-inoculation relative to day 3 (D5/D3; log2 fold change or log2FC: 1.88 and 1.84), on day 7 relative to day 3 (D7/D3; 2.34 and 2.33) and in the sawdust assay (4.72 and 3.74), all with padj < 0.05. The GI3 gene was not up-regulated in any of the contrasts (log2FC ranging from 0.18 to 0.72).

The gene’s variation graph comprises 1,041 segments. Six haplotypes pass through the gene and four are absent. The ‘Variation tube map’ shows their paths, page by page, as the gene exceeds the display limit of 500 nodes (Figure 6D).

##### Interoperability with JBrowse

The ‘Genome browser’ tab incorporates JBrowse 2, which reads the sequence, genes, transposable element copies, islands and assembly segments directly from the GKG (Figure 6B). For the laccase gene, it shows a transposable element copy, te_GBNJ3R2_hap1_4915, whose position overlaps with that of the gene. The **‘**Open in JBrowse**’** button also opens an external JBrowse instance, such as that on the South Green Genome Hub, at the locus of the published annotation (Supplementary **Text 1**.15).

The tools in the ‘Groups’ tab of the GKG Explorer help to clarify the discriminants that distinguish pathogenic isolates from non-pathogenic ones. In the ‘Groups’ tab, the ‘Pathogenic’ button creates two groups based on the organisms’ metadata: ‘pathogenic: yes’ (GBGI3R1, GBNJ3R1 and GBNJ3R2) and ‘pathogenic: no’ (the other five species). The unit of analysis is the individual: the two haplotypes of GBGI3R1 or GBNJ3R2 are each counted once. The pathogen group thus comprises three individuals across two isolates, with NJ3 appearing twice (GBNJ3R1 and GBNJ3R2). The similarity threshold of 80% sets the minimum expected level of homogeneity within a group; with five non-pathogenic species, it allows for only one of them to carry the element. Elements specific to a group are retained (Figure 7A). The analysis distinguishes between four types of elements:

- pangenes, based on their presence or absence in each individual;
- snarl sites, based on the allele: an allele carried by all pathogens and at most one non-pathogen;
- shared regions, sequences of graph segments carried by a single group, based on the carriers of each segment;
- transposable element cliques located within these regions.

**Figure 7.**
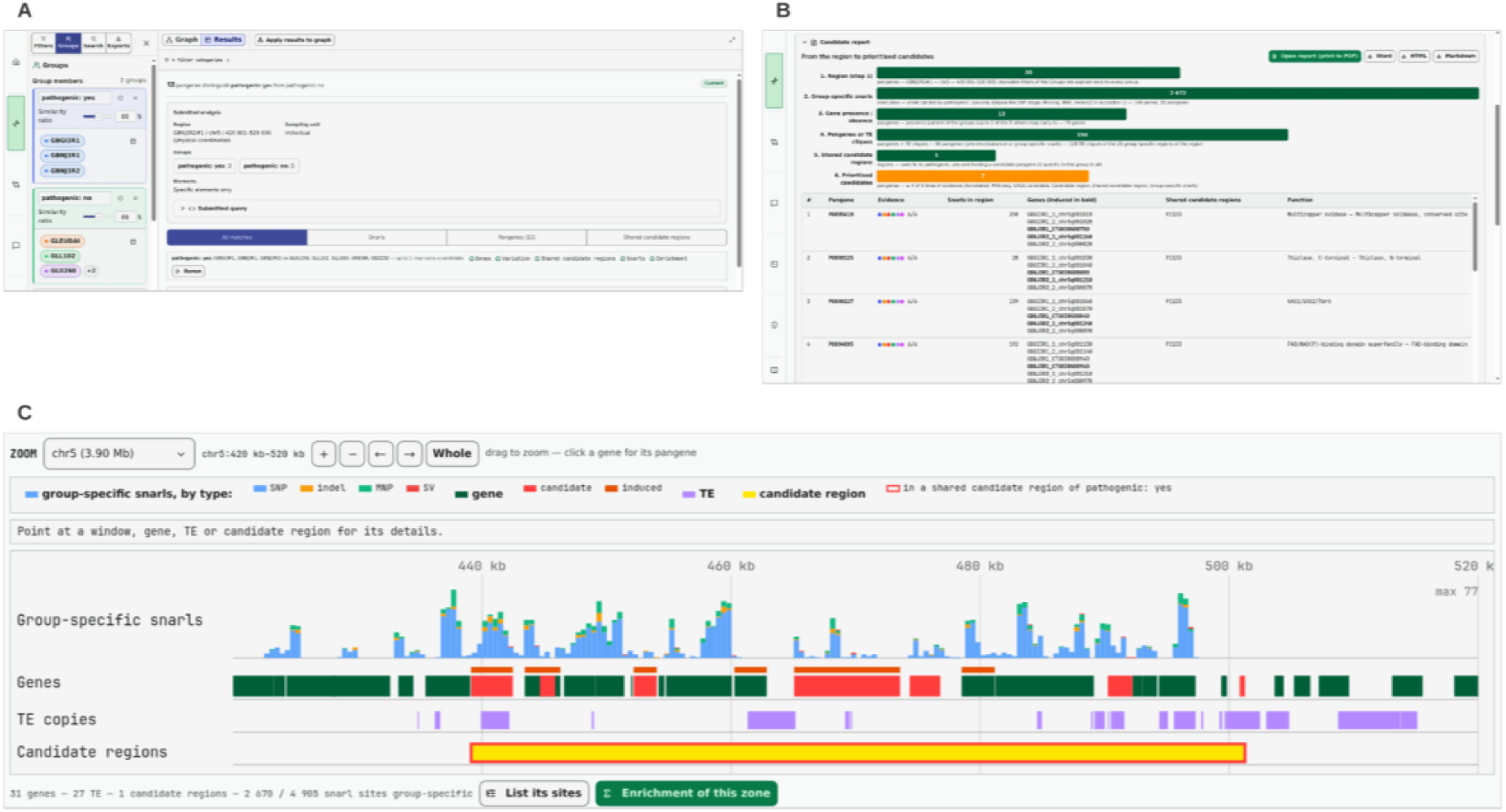
Discriminant features of pathogens on the laccase island. (**A**) ‘Groups’ tab: ‘pathogenic: yes’ and ‘pathogenic: no’ groups, 80% similarity threshold, group-specific features. Result: 13 pangenes distinguish ‘pathogenic: yes’ from ‘pathogenic: no’ on GBNJ3R2#1, chromosome 5, from 420,001 to 520,000 bp. (**B**) Candidate report: 30 pangenes from GBNJ3R2#1 in the region, 2,672 snarl sites specific to pathogens, 13 discriminant pangenes based on presence/absence, 1 shared candidate region specific to pathogens and harbouring a candidate, 7 prioritised candidates, including PG005610 with 6 out of 6 pieces of evidence. (**C**) Histogram of group-specific snarl sites, by window and by type, showing genes, transposable element copies and the GBNJ3R2#1 candidate region.

##### Other groupings are possible

The ‘Group by…’ buttons allow users to form groups as they see fit (up to one group per individual) or by using other metadata relating to the organisms: species, continent, country, lifestyle, nuclear status, or external group. The sampling unit is set in the ‘Filters’ tab (‘Sampling unit’). By default, ‘Group haplotypes’ counts each individual once; ‘Count separately’ counts each haplotype separately, so that the two haplotypes of GBNJ3R2 and those of GBGI3R1 are included separately in the pathogen group. The stackable pangenes filter calculates their partition at the level of haplotypes, individuals, organisms, species or groups in the tab. The results table can also recalculate the partition according to different metadata (‘group partition by’). The haplotypes remain visible in the snarl site table, with a column for each individual specifying the allele of each of its haplotypes, separated by a vertical bar, or a dot where no path passes through the site (Supplementary Figure 1.11B).

On GBNJ3R2#1, the region contains 30 pangenes. Thirteen of these are pathogen-discriminating based on presence-absence: they are present in pathogens and absent from at least four of the five non-pathogens. They comprise 70 genes.

The snarl sites describe the discriminant elements at the allele level. In the window, 2,672 sites carry an allele specific to pathogens, distributed across 106 genes and 35 pangenes, and no site carries an allele specific to non-pathogens. The histogram breaks them down by window and by type (single nucleotide polymorphism or SNP, indel, MNP, SV) along the region, with structural annotation elements (genes, TEs and islands) from GBNJ3R2#1 shown above (Figure 7C).

The candidate report brings these elements together (Figure 7B). Based on their presence or absence, or on their snarls, 36 pangenes stand out as discriminant features between pathogenic and non-pathogenic isolates, with 118 TE cliques from 20 regions specific to the group. Two shared candidate regions are specific to pathogens, one of which, PI133, harbours a candidate pangene. The report identifies 7 pangenes that fulfil at least four of the six criteria. PG005610 tops the list with six criteria: the presence of functional annotation, differential expression (DE), candidate gene score (≥ 1), location in a candidate region, location in a shared candidate region, and 250 snarl sites specific to pathogens as defined in the report (80% of individuals carrying it on at least one of their haplotypes). The table of discriminant features is in Supplementary Text 1.15.

The pangene PG005610 is present in all pathogenic isolates and in one non-pathogenic isolate, *G. sinense*. Within the GBNJ3R2#1 gene region, the graph contains 343 snarl sites: 269 SNPs, 42 MNPs, 30 indels and 2 structural variants. The five haplotypes of pathogenic isolates carry a unique allele specific to them at 202 snarls. *G. sinense* carries a different allele at 186 of these snarls and has no path at the remaining 16; the four other non-pathogenic species have no path at any of these snarls. At the remaining 141 sites, several alleles segregate within the *G. boninense haplotypes* examined. The separation of the two allele groups therefore relies, in practice, solely on comparison with *G. sinense*.

#### Locating the gene using Cypher queries

The saved queries identified the same gene without using the GKG Explorer. R7′ identified 9 induced laccases located within candidate regions. Two genes from PG005610, the one from the previous study and the one from GBNJ3R2, were the only ones induced as early as D5/D3. R13′ gives the positions of the six genes of the pangene and their candidate region. The queries and their results are in Supplementary Texts 1.11 and 1.15.

#### Checking with the chatbot

The chatbot receives two questions in English. For the first, it identifies eight of the nine laccases from R7′, including the two from PG005610. For the second, it identifies the pangene and the induction of the gene, but not its position. Each response displays the Cypher queries it has executed (Supplementary Text 1.15).

All three methods of accessing the GKG database yield comparable results for the region under study. The GKG Explorer starts with the identifier from the previous study, locates the gene and its region on a different assembly, then narrows the region down to a few pathogen-discriminating pangenes, with PG005610 as the top priority. For this laccase, what distinguishes the pathogens is not the presence of the gene, which *G. sinense* also carries, but rather a series of alleles specific to the pathogenic isolates.

## Discussion

A previous study had described a candidate region for aggressiveness in an NJ3 assembly (Camus-Kulandaivelu et al. 2026). To meet new requirements in integrative pangenomics, we have developed Genomint-GKG Fungus Edition using a 3-tier architecture, incorporating a conversational agent into the backend, with ‘back-gkg’ acting as middleware between the GKG database and the other Genomint components (‘core-ai’, GUI). We validated its performance on a population of 8 samples from 6 species of the same genus (7 isolates represented), comparing 6 samples, each with a single assembly, and 2 samples with third-generation, haplotype-resolved and telomere-to-telomere (T2T) assemblies; as well as on the counts and differential expression from two transcriptomic experiments on three of the samples. The GKG repositions the laccase island on the panel’s variation graph, incorporating annotation, comparative genomics, transposable elements and expression data for each assembly. The island region can now be studied at the same locus across the seven isolates, and the discriminant analysis highlights pan-regions (or shared regions), pangenes and candidate alleles.

### Contributions to the scientific community

Genomint-GKG and GSP-GKG, at TRL 4–5 (Technology Readiness Level: validation in a representative environment), can be used by the scientific community working on similar studies.

#### Projection of physical annotation onto the variation graph

Absolute coordinates are used to select regions. A window displays the genes from all haplotypes, along with their function, annotation, families, pangenes, etc. The objects from each assembly can thus be compared at the same locus, within a single window, such as the laccase pangene in the use case.

#### Conversational assistant and data access

Generative artificial intelligence (AI) is a recent tool that enables the extraction of semantics from abstract data and is beginning to be used to facilitate the exploitation and use of large biological databases. For example, KnetMiner (Hassani-Pak et al. 2021) uses an AI assistant (Graph Chat, subject to authentication and a maximum of 10 messages per day) to summarise results extracted from the knowledge base, which focuses on candidate genes (agronomy).

In Genomint-GKG, users can use AI to formulate complex queries via the ‘core-ai’ service, which queries the graph solely via the ‘back-gkg’ API, the only service that accesses the database, in read-only mode.

These two separate services allow for a more modular use of the Genomint-GKG application, making ‘core-ai’ optional.

#### A web interface for querying the GKG in three different ways

Querying a Neo4j knowledge graph requires knowledge of the database schema and the ability to write queries in the Cypher language. Most genomic web applications rely on filtering systems based on physical regions or keywords relating to objects, which amounts to a “fill-in-the-blanks” query system. Thus, Ortho_KB produces CSV tables (comma-separated values), KnetMiner produces semantic networks, and PanAbyss produces variation graphs and shared regions in CSV format.

Genomint-GKG combines all three modes, filters (GKG Explorer), natural language (GKG Chatbot) and Cypher queries (GKG Editor), making it appealing to a wide range of users, from non-computer scientists to computer scientists. GKG Explorer offers numerous features, use cases and views, and acts as a hub for quickly searching for information within the GKG. Notably, Genomint-GKG offers 14 different types of visualisation, in particular the ‘Variation tube map’, which displays absolute coordinates on the graph. GKG Explorer facilitates interoperability with other (pan)genomic information systems to extend the analysis of GKG data.

Despite its numerous features, its consistent notation and streamlined design ensure a seamless user experience.

#### Use case

The degradation of the woody tissues at the base of the stem is a characteristic symptom of oil palm infection by *G. boninense*. This degradation results from the activity of cell wall degrading enzymes (CWDEs), including laccases. This laccase activity correlates with the aggressiveness of the isolates (Breton et al. 2006). The gene GBNJ3R1_CTG030G00750, which encodes a laccase and is part of the pathogenicity island GBNJ3R1_CTG030PI020, is significantly and strongly induced by oil palm sawdust in the aggressive isolate NJ3, leading Camus-Kulandaivelu et al. (2026) to hypothesise a role for this gene in the aggressiveness of the NJ3 isolate.

We selected the region GBNJ3R2_1_chr5_420001-520000 (100 kb), centred on the island GBNJ3R2_1_chr5_PI_439121_501270, which contains, at its 5’ end, the GBNJ3R2_1_chr5g001160 gene coding for laccase as a use case to 1) validate the correct functioning of the Genomint-GKG system, 2) to assess the contribution of the variation graph approach compared with a conventional approach based on aligning the region to a reference genome, and 3) to study this region in a super-pangenomic context.

1) We validated Genomint-GKG across its three modes: GKG Explorer, GKG Chatbot and GKG Editor. In GKG Explorer mode, we implemented and demonstrated the various panels.

The use case was both sufficiently well-known and complex to test the system properly. Users confirmed that the tool met the need for local exploration of population diversity within a pangenomic context. They were satisfied with the tool’s design philosophy, which first allows the entire diversity contained within the graph to be filtered across a defined region to better understand the structure of that diversity, then enables characteristics to be discriminated between defined groups, and finally allows the projected information to be summarised for a target genome.

2) We observed a significant increase in the number of variations using the variation graph approach, particularly for regions absent from the reference and also in terms of the isolates affected by the variations: 51% of the snarl alleles in the region have no equivalent among the paftools variants, and 241 insertions absent from the reference can only be represented by the graph (Supplementary Table 1.16B).
3) It is not simply the presence or absence of the gene coding for this laccase that would explain a difference between pathogenic and non-pathogenic strains, as this gene is present in the non-pathogenic species *G. sinense. However, the gene carried by G. sinense* exhibits numerous variations compared to that of *G. boninense*. At 202 of the 343 snarl sites in the gene, the haplotypes of the pathogenic isolates carry an allele specific to them. *G. sinense* carries a distinct allele at 186 of these sites. At the remaining 141 snarl sites, the haplotypes of *G. boninense* are polymorphic.

One hypothesis to be tested is that the first group of alleles (intergroup) is linked to pathogenicity, while the second (intragroup) is linked to the level of aggressiveness of the pathogenic isolates. If some of the variations are missense mutations, one could examine the differences in the 3D structural models of the proteins (AlphaFold).

The use case did not identify a pangene specific to pathogenic isolates. Three findings converged on the laccase. Its family was present in all seven isolates. Its pangene PG005610 encompassed the five pathogenic haplotypes and *G. sinense*. Its expression increased only in isolate NJ3.

These findings are not contradictory, as they do not address the same question. Orthology indicates the presence of a family across multiple loci in the genome, whilst a pangene describes genes exhibiting sequence homology and located at the same locus. Expression data enable us to determine whether an annotated gene is indeed expressed and under what conditions. Because the pangene is shared with a non-pathogenic isolate, it is the allelic forms that distinguish pathogenic from non-pathogenic isolates when the pangene is present. The simplest hypothesis would be a gene family common to the genus, in which the group of haplotypes defined by several snarls within a pangene would be specific to the pathogenic species. Within this group of haplotypes specific to pathogenic isolates, there would be allelic variation present at several sites, which could be implicated in the individual variability in the aggressiveness of the isolates.

This interpretation assumes the two scales of family. Representing gene families in a pangenome graph remains an open need (Bocs et al. 2026). The GKG represents them at two levels, the orthogroup and the pangene. The candidate region helps to prioritise tests, but does not prove a link with pathogenicity.

### Comparison with existing tools

Like PanAbyss, Genomint-GKG integrates a pangenomic variation graph into a property graph database (Neo4j) and, like KnetMiner, it links genes to their associated knowledge within a knowledge graph. It thus combines the two approaches into a new (pan)genomic information system comprising (i) a knowledge graph designed to be generic and modular so that it can be applied to other organisms, the GFA Knowledge Graph (GKG, Neo4j), (ii) a workflow using a projection index to instantiate the database, and (iii) a user-friendly web application, Genomint-GKG.

Since 2021, a number of knowledge graphs in comparative (pan)genomics based on Neo4j have been developed: KnetMiner (Hassani-Pak et al. 2021), PanTools (Jonkheer et al. 2022), Ortho_KB (Imbert et al. 2023) and the mobile element knowledge graph (https://osf.io/preprints/biohackrxiv/m7xr6_v1), demonstrating a growing interest in this type of tool.

The GKG has a core of 7 mandatory node labels: (i) ‘organism’, ‘assembly’, ‘gfa_walk’, (ii) ‘segment’, ‘sequence’ and (iii) ‘mRNA’ and ‘gene’, which correspond in PanAbyss to (i) ‘stat’, (ii) ‘node’, ‘sequence’ and (iii) ‘annotation’ respectively. In instance 4.0.1, the chromosome of each haplotype is represented by ‘gfa_walk’, and ‘sequence’ contains only the bases of segments longer than 50 bp, via the ‘HAS_SEQUENCE’ relationship; shorter segments retain their bases in the ‘seg_seq’ property. To structure our graph-based schema, we have introduced the concept of modules, as in Chado, to group nodes in a biologically coherent manner: (i) ‘genome’, (ii) ‘pangenome’ and (iii) ‘gene’. The other modules and the metanode, described in the Results section, complement this core without altering it.

The two systems differ primarily in how annotations are projected. A variation graph contains only segments, the links between them and the haplotype paths. The annotation remains on each assembly, in its own coordinates. PanAbyss stores on each node its starting position on each genome, along with the minimum, maximum and average of these positions. GFF or GTF (Gene Transfer Format) files are loaded after the graph, one file per haplotype. A node is linked to an annotation when its position on that genome falls within the annotation’s interval, or when it overlaps with the start of the annotation. This link, ‘annotation_link’, has no properties, and all objects in the GFF are given the same label, ‘Annotation’.

The choice of coordinate reference system also distinguishes these tools. The positions of PanAbyss nodes are numbered 0-based, half-open, like GFA paths, whereas the associated GFF3 annotations are numbered 1-based, inclusive. SaVanache, a visualisation interface for variation graphs (Mohamed et al. 2026), displays variations relative to an interchangeable pivot genome and reads annotations in BED format, relative to this pivot, or in GAF (Graph Alignment Format), which is coordinate-independent. By choosing BED over GFF3, SaVanache remains in interbase coordinates from start to finish, like GFA paths and Chado. Genomint-GKG, by contrast, combines both conventions, like PanAbyss, but it explicitly converts the coordinates during projection and adds an absolute axis common to all chromosome haplotypes, independent of any reference genome, on which alleles within the same bubble share the same coordinates. Like SaVanache’s pivot genome, Genomint-GKG’s projection assembly is interchangeable, but it is used solely to capture and display physical coordinates: queries are made on the absolute axis.

The GKG retains the annotation of each assembly as it was produced, including its coordinates and the source declared in the GFF3 file. The segments in the graph are first assigned an absolute coordinate, common to all haplotypes of a pangenomic chromosome. The absolute axis is constructed on the graph, based on the order of the segments in the paths of all haplotypes, and not on a reference genome. Genes and transposable element copies are additionally linked to the identified segments via the ‘OVERLAPS_SEGMENT’ relationship, which specifies the position of the overlap within the segment (‘offset’) and its length (‘overlap_length’); a segment that is partially covered is therefore described to the nearest nucleotide. Each object type also retains its own label, while PanAbyss groups them under ‘Annotation’. The calculation is detailed in the Materials and methods section.

### Limitations

Creating a variation graph on a relatively divergent multi-species panel required us to use PGGB rather than Minigraph-Cactus to avoid losing chromosomes with sequences that were too divergent. This sequence divergence may result both from the biological reality of divergence between the species studied and from artefacts linked to different sequencing and assembly methods, which introduce alignment biases. For example, variations carried by *G. sinense* appear in the variation graph but not in the paftools variants: this could be explained by alignments from this assembly that are too short or too fragmented, which are excluded by paftools’ 5 kb threshold, though this does not rule out a configuration issue.

The region studied spans 100 kb and the number of samples is relatively small, but these are precisely the characteristics required to test and validate this type of new system; the tool has also been tested on a complete chromosome. Finally, certain features still need to be developed, such as the annotation of snarl effects.

### Perspectives

Several avenues will be explored to continue this work.

#### Standards

Work on naming conventions, controlled vocabularies and ontologies forms part of the continuous improvement process. Building the GKG using BioCypher (Lobentanzer et al. 2023), which produces the same import files (CSV) for Neo4j as the current workflow, would formally link each label to an ontology (schema_config.yaml), provided that the ontology is extended to include objects from the variation graph (segments, paths, snarls, pangenes), which are not yet described by any ontology.

#### Interoperability

Genomint-GKG already exports its selections in GFA, FASTA and GFF3 formats and displays the graph paths in a ‘Variation tube map’. We plan to extend data exchange to related tools, such as PanAbyss and sequenceTubeMap, and to Genome Hubs that distribute annotated genomes.

#### Model

Other omics layers may be added to the existing modules. The model also provides for methylation data (epigenomic module): DNA methylation profiles obtained via nanopore sequencing. Metabolism, and indeed metabolomics, would follow. Like transcriptomics, this requires replicates to compare isolates.

#### Functionalities

We plan three developments. First, we will quantify expression on each allele when data permit. Second, we will join snarls to model major structural variations. The third will also enable the generation of a pangenomic annotation report (based on absolute coordinates), which is more comprehensive than a report on a single genome, as the latter only displays physical coordinates for a single assembly.

#### Applications

Genomint-GKG Fungus Edition, at TRL 4–5, will be used for further studies on fungi. Subsequently, larger genomes, such as those of plants (380 Mb for rice or citrus fruits), will put the model and query times to the test, whilst the variation graph layer already accounts for 88% of the CSV volume for ten fungal assemblies. These tests will determine the development of a Crop Edition. From a biological perspective, the study of variation in *G. boninense pathogenic isolates* at candidate genes and their specific alleles will require further investigation, notably through the inclusion of a larger number of pathogenic isolates. Integrating expression data from several isolates and their host, the oil palm, e.g. the HIVE workflow (Calia et al. 2025), will then let us address regulation questions, e.g. the GENIAL workflow (Multari et al. 2026).

#### Coordinates and scaling

The GKG currently combines two coordinate conventions: 1-based, inclusive bounds for annotated objects and the absolute axis, and interbase for GFA paths, segment positions and offsets. A consistent system, entirely based on the interbase coordinate system as in Chado and as already implemented by SaVanache, would simplify overlap queries, whether entered manually or through the assistant. It would also represent an insertion absent from one of the sequences as a coordinate of zero length on that sequence. Region-based queries rely on range indexes on the absolute axis; partitioning the genome into hierarchical blocks (binning), such as that used in the UCSC browser (Kent et al. 2002), could speed them up on very large pangenomes. The absolute axis itself is a one-dimensional linearization of the chromosome graph, comparable to the columns of a multiple alignment, and not a learned embedding. Three kinds of vectors could complement the GKG, each with a distinct role. First, text embeddings of the metanode cards and ontology terms would let the assistant map a question to node labels and ontology terms (for instance "laccase" to the matching GO and InterPro terms) before writing the Cypher query. This addresses the failure observed when the question does not state where the annotation is stored (section 2.5.4). Second, sequence embeddings from protein language models such as ESM-2 (Lin et al. 2023) could be stored as properties of ‘mRNA’ nodes to retrieve proteins by sequence similarity beyond orthology. Third, graph embeddings, computed with node2vec (Grover & Leskovec 2016) or GraphSAGE (Hamilton et al. 2017) on the annotation and omics subgraph without the ‘segment’ layer, would encode the context of each gene: functional annotation, expression, co-expression and comparative genomics. GraphSAGE is inductive, so the mRNAs of new isolates or releases could be embedded without retraining, and the sequence embeddings above could serve as node features. These vectors would be stored in a vector index. They do not replace range indexes, which alone guarantee a complete answer across a region, but they would add a search by contextual similarity. Such a search would be exposed as an additional tool of back-gkg, under the same read-only control path, and would also be available to the conversational assistant.

## Conclusion

The GKG proposes a generic, standardised knowledge graph schema, organised into knowledge modules anchored to ontologies, and is therefore reusable for other organisms. Genomint-GKG turns this into a comprehensive information system. The construction workflow and its import scripts generate the Neo4j database, and the application relies on services deployed in Podman containers. The second database, AAGP-GKG (Asian-African *Ganoderma* Pangenome GFA Knowledge Graph), follows the same pipeline and the same model, and Genomint-GKG supports it without modifying the application.

GKG and Genomint demonstrate that we can query, within a single space, the structure of a haplotype-resolved pangenome, annotation, comparative genomics and expression. In the case of laccases, the resource identifies a published result. Among the induced laccases located in a candidate region, only one, the laccase, is induced as early as the fifth day. Its family is present in all seven isolates, and *G. sinense* carries it at the same locus. What distinguishes the pathogens is the allele, carried identically by the five pathogenic haplotypes. The resulting hypothesis is that of an allele specific to pathogens, which is more strongly mobilised in the aggressive isolate.

The use case also establishes a rule of use. The conversational assistant makes exploratory questions accessible to biologists. A response from the chatbot only becomes citable once it has been verified by an explicit query.

Several community needs for using pangenome graphs, such as high-level queries, multi-omic integration or graph versioning (Bocs et al. 2026), find a first answer here, for the genus *Ganoderma*.

## Materials and methods

### Deployment, data model and database construction

#### Deployment and versions

Genomint-GKG was developed over the course of two internships, the reports of which detail the architecture, API contracts, security and user interface (Robin 2026; de Boisseson 2026). The three layers described in the Results section (Figure 1) are deployed as Podman containers without administrative privileges on a single server; each is declared as a systemd service via a quadlet file and restarted in the event of a failure. The backend layer also includes a Valkey cache and a telemetry service (Table 2). The GKG database runs in its own container, under a dedicated service account. A systemd unit restarts it when the server boots, and an application update does not affect it. The Caddy reverse proxy runs on the host, handles TLS (Transport Layer Security) termination and is the only open gateway to the outside world. The application services and the database services are grouped into two separate systemd targets, allowing them to be stopped and restarted independently (Figure 8).

**Figure 8.**
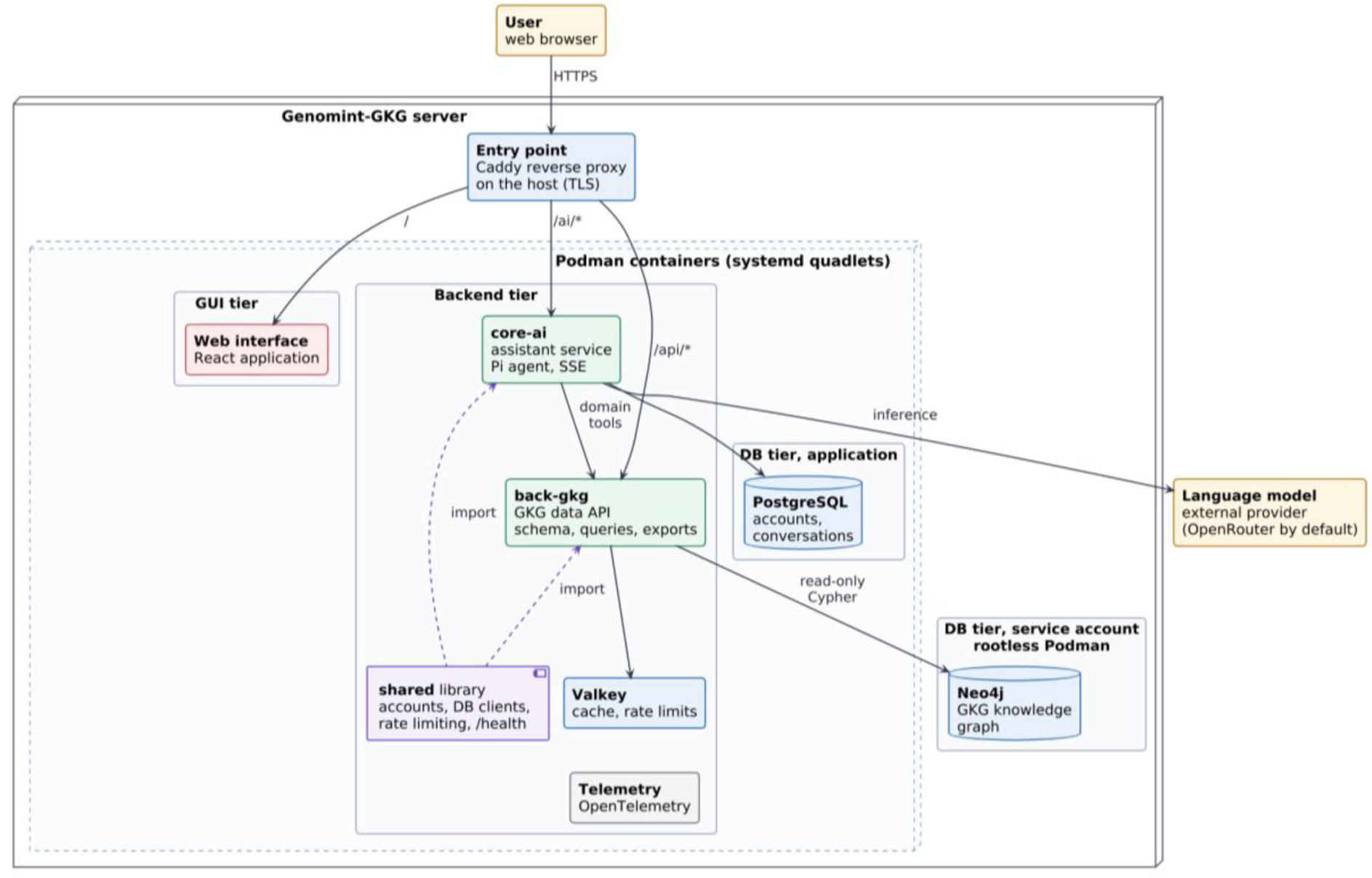
Deployment of Genomint-GKG on the CIRAD server. The Caddy reverse proxy on the host handles TLS termination and routes requests to the web application, to ‘core-ai*’* (/ai/*) and to ‘back-gkg*’* (/api/*). The application, the two services, the Valkey cache, the telemetry and PostgreSQL run in Podman containers, declared as systemd services via quadlet files. The GKG’s Neo4j database runs in a Podman container without administrative privileges, under a service account. The language model comes from an external provider (OpenRouter by default).

**Table 2.** Versions of Genomint-GKG components.

| **Component** | **Technologies and versions** |
|---|---|
| Web interface | *React 19.2, TypeScript 7.0, Vite 8.1, Cytoscape.js 3.34 for graph rendering, TanStack Query 5.101* |
| ‘*back-gkg*’ and ‘*core-ai*’ services | *Python 3.14, FastAPI 0.139, Pydantic 2.12, Uvicorn 0.51, NetworkX 3.6* |
| Shared library ‘shared’ | *SQLAlchemy 2.0, Alembic 1.18, asyncpg 0.29, pgvector 0.5, PyJWT 2.8 (RS256 signature), argon2-cffi 23.1, Neo4j client 5.20, Redis client 8.0, Tenacity 8.0* |
| Databases and cache | *Neo4j Community 2025.10 in production (image 5.20 in development)*, *PostgreSQL* 18 with the *pgvector extension* and an HNSW (Hierarchical Navigable Small World) index on messages, *Valkey* 9 |
| Observability | *OpenTelemetry SDK* (software development kit) and OTLP (OpenTelemetry Protocol) exporter *1.44, Jaeger data collection* |
| Delivery | *Podman* for building and publishing images, GitLab CIRAD registry, systemd services declared as quadlets, GitLab continuous integration (Ruff and MyPy for Python, Biome and Vitest for TypeScript, SonarQube static analysis) |
| Language model | external provider, Mistral AI API, mistral-medium-3.5 model for use case responses |

#### Design principles and data model

The model follows the logic of the *Chado schema*, with generic genomic entities that are localised and linked to one another; specific information is encapsulated within types and properties rather than through a proliferation of labels. All composition relationships follow the child → parent rule ‘PART_OF_<PARENT>’ (‘PART_OF_GENE’, ‘EXON_PART_OF_TRANSCRIPT’, ‘PART_OF_ASSEMBLY’…). Each card in the metanode is linked to its ontology term or controlled vocabulary term (‘HAS_ONTOLOGY_TERM’, ‘HAS_DBXREF’, ‘HAS_CV_TERM’).

Labels and concepts without an external class are linked to the internal vocabulary ‘cv:GKG_term’. Vocabularies and cross-reference databases are listed in the ‘*controlled_vocabulary*’ *nodes*, two of which are specific to this resource: *CV_famTF* for transcription factor families and *CV_fungal_pathogenicity* for pathogenicity categories without an external reference. Ontology terms, those from the Gene Ontology and the Sequence Ontology, as well as those from ‘cv:GKG_term’ and CV_fungal_pathogenicity, are ‘ontologies’ nodes. Identifiers from external databases (InterPro, Pfam, KEGG, etc.) and the CV_famTF families are ‘dbxref’ nodes. Each is linked to its vocabulary via ‘PART_OF_CV’.

#### Instantiating the graph database: workflows, programs and versions

The instance is generated by the versioned GKG Snakemake workflow, which constructs the graph. It converts the outputs from the analysis tools into Neo4j’s offline import format. Loading our graphs into Neo4j Community requires ‘*neo4j-admin database import full*’, which requires CSV files with standardised headers: ‘id:ID’ and ‘:LABEL’ for nodes, and ‘:START_ID’, ‘:END_ID’ and ‘:TYPE’ for relationships, with each property bearing its declared type.

The steps in the workflow for constructing a GKG instance are described in Table 3. For the GSP-GKG v4.0.1 instance, the GKG workflow executed thirty-six rules using Snakemake 9.4.0 and Python 3.9.23 within Meso’s conda environment, followed by three steps to convert to the published schema. A unified Apptainer image (gkg_3.8.0.sif, Python 3.11) is also provided. A script first generates the graph core from the GFA and GFF3 files, after which the enrichment modules are applied successively to the import directory. This incremental approach allows a module to be recalculated without rebuilding the core.

**Table 3.**
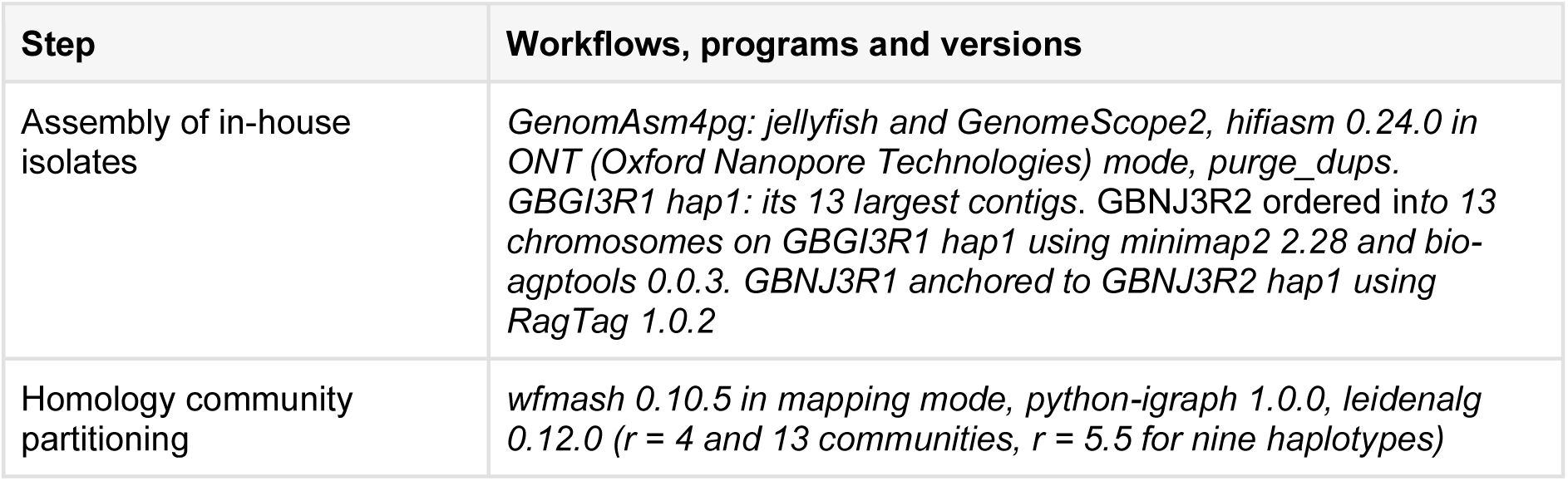
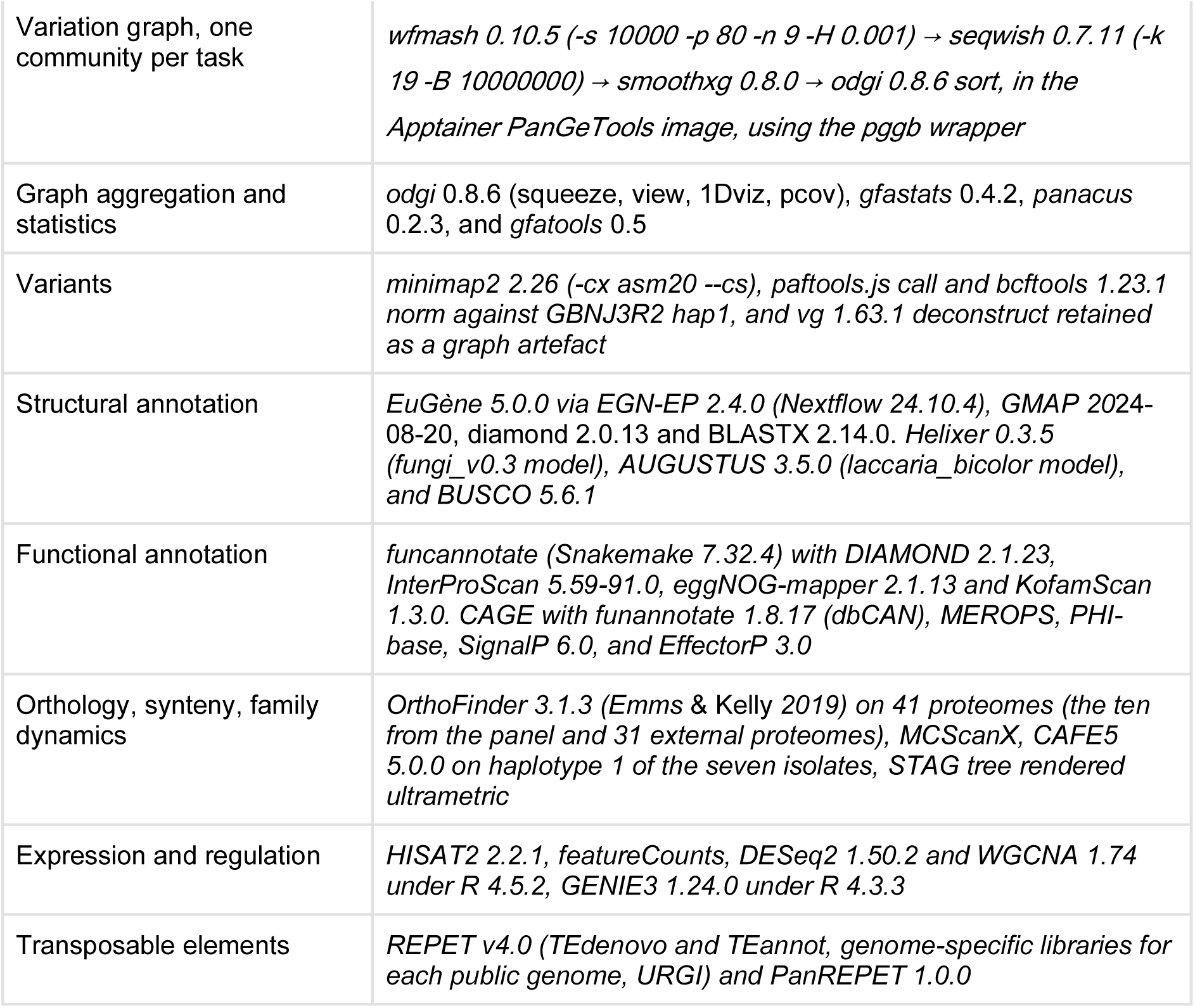
Upstream pipeline, tools and versions that generate the inputs for the workflow.

| **Step** | **Workflows, programs and versions** |
|---|---|
| Assembly of in-house isolates | *GenomAsm4pg: jellyfish and GenomeScope2, hifiasm 0.24.0 in ONT (Oxford Nanopore Technologies) mode, purge_dups. GBGI3R1 hap1: its 13 largest contigs*. GBNJ3R2 ordered in*to 13 chromosomes on GBGI3R1 hap1 using minimap2 2.28 and bio-agptools 0.0.3. GBNJ3R1 anchored to GBNJ3R2 hap1 using RagTag 1.0.2* |
| Homology community partitioning | *wfmash 0.10.5 in mapping mode, python-igraph 1.0.0, leidenalg 0.12.0 (r = 4 and 13 communities, r = 5.5 for nine haplotypes)* |
| Variation graph, one community per task | *wfmash 0.10.5 (-s 10000 -p 80 -n 9 -H 0.001) → seqwish 0.7.11 (-k 19 -B 10000000) → smoothxg 0.8.0 → odgi 0.8.6 sort, in the Apptainer PanGeTools image, using the pggb wrapper* |
| Graph aggregation and statistics | *odgi* 0.8.6 (squeeze, view, 1Dviz, pcov), *gfastats* 0.4.2, *panacus* 0.2.3, and *gfatools* 0.5 |
| Variants | *minimap2 2.26 (-cx asm20 --cs), paftools.js call and bcftools 1.23.1 norm against GBNJ3R2 hap1, and vg 1.63.1 deconstruct retained as a graph artefact* |
| Structural annotation | *EuGène 5.0.0 via EGN-EP 2.4.0 (Nextflow 24.10.4), GMAP 20*24-08-20, diamond 2.0.13 and BLASTX 2.14.0. *Helixer 0.3.5 (fungi_v0.3 model), AUGUSTUS 3.5.0 (laccaria_bicolor model), and BUSCO 5.6.1* |
| Functional annotation | *funcannotate (Snakemake 7.32.4) with DIAMOND 2.1.23, InterProScan 5.59-91.0, eggNOG-mapper 2.1.13 and KofamScan 1.3.0. CAGE with funannotate 1.8.17 (dbCAN), MEROPS, PHI-base, SignalP 6.0, and EffectorP 3.0* |
| Orthology, synteny, family dynamics | *OrthoFinder 3.1.3 (Emms* & Kelly *2019) on 41 proteomes (the ten from the panel and 31 external proteomes), MCScanX, CAFE5 5.0.0 on haplotype 1 of the seven isolates, STAG tree rendered ultrametric* |
| Expression and regulation | *HISAT2 2.2.1, featureCounts, DESeq2 1.50.2 and WGCNA 1.74 under R 4.5.2, GENIE3 1.24.0 under R 4.3.3* |
| Transposable elements | *REPET v4.0 (TEdenovo and TEannot, genome-specific libraries for each public genome, URGI) and PanREPET 1.0.0* |

The import directory contains all the files required for import into Neo4j, namely the CSV files, scripts, import parameters, validation report, schema description, data source and integrity checks. For instance 4.0.1, the workflow inputs take up 3.14 GB (429 files), of which 1.94 GB is for the GFA. The import CSV files total 14.0 GB, 4.5 times as much, and 1.78 GB once compressed. The loaded database occupies 31.0 GB, of which 8.0 GB is index data, and its dump is 6.8 GB.

#### Identifiers

The haplotype number is a naming convention in pangenomics, useful for at least diploid organisms whose assembly has been resolved at the haplotype level. Assembly identifiers follow the PanSN specification (Garrison 2022; https://github.com/pangenome/PanSN-spec), sample#haplotype#contig: GBNJ3R2#1 refers to GBNJ3R2 haplotype 1. Pangene identifiers depend on the instance and are cited alongside it: the laccase pangene is PG005610 in instance 4.0.1. In the database, the identifier is prefixed with its type: ‘pangene:PG005610’ for this pangene and ‘family:OrthoFinder:OG0000070’ for its family. A Cypher query must use this format.

### Calculation of absolute coordinates and projection indexes

In the GFF3 file, each gene has the source from which it was derived, and this source is loaded into the graph as is. The annotations are then projected onto the graph segments they cover. The resource therefore carries two coordinate systems for each positioned object: those of the original assembly, and those calculated relative to the variation graph’s reference frame.

Calculation of absolute coordinates for segments: for each pangenomic chromosome, the segments are traversed in the order of the graph. A segment begins immediately after the previous segment that ends furthest away. Its end position then depends on its length. This calculation creates a single coordinate system for all haplotypes on the chromosome. The properties ‘absolute_start’ and ‘absolute_end’ are present on the following node labels: ‘gfa_walk’, ‘segment’, ‘snarl_allele’, ‘variant’, ‘gene’, ‘mRNA’, ‘ncRNA’, ‘exon’, ‘CDS’ (coding sequence), ‘UTR’ (untranslated region), ‘pangene’, ‘te_copy’, ‘te_match_part’, ‘te_clique’, ‘genomics_island’ and ‘synteny_block’.

The GKG pipeline creates a separate index for each chromosome. The workflow reads its path from the GFA file. It then records, in order, the start position, end position, identifier and orientation of each segment. This index then enables the rapid retrieval of segments covered by an annotation (Figure 3).

To place an annotation on the graph, the *workflow* first converts its GFF3 coordinates to the system used by the GFA. It then searches for the first segment affected, and subsequently traverses the following segments until the end of the annotation. For each overlapping segment, it calculates the annotation’s position in the common reference frame, taking into account the segment’s orientation. The minimum and maximum positions obtained become ‘absolute_start’ and ‘absolute_end’. For a gene or a transposable element, an ‘OVERLAPS_SEGMENT’ relationship is created with each overlapping segment. This indicates the position and length of the overlap. Each chromosome is processed separately and in parallel. The workflow stops if a sequence does not have a corresponding path in the GFA. The exact position of each step in a path is carried by the ‘STEPS_THROUGH’ relationship. It is this relationship that enables the conversion from absolute coordinates back to the physical coordinates of a gene on its assembly.

Unlike Chado, which stores its coordinates in interbase, the GKG combines two conventions. The physical coordinates of objects (‘start’, ‘end’) and their absolute coordinates (‘absolute_start’, ‘absolute_end’) follow the GFF3 convention: they count nucleotides from 1, inclusive. Paths in the GFA format, the positions of segments on their first path (‘start’ and ‘end’ of the ‘segment’) and the offsets (‘offset’) carried by the relationships, which inherit these values, follow the interbase convention: they are 0-based, half-open. The ‘back-gkg’ service also converts the coordinates to interbase for the JBrowse genome browser, which displays them 1-based.

### Recording of assistant conversations

The ‘core-ai*’ service* logs the conversation in the relational database before opening it, so that a conversation which cannot be logged is not opened. Pi is a separate process that communicates with the language model via a JSONL (JSON Lines) channel. Events are broadcast to the browser via server-sent events (SSE).

### Use case: genome panel and analyses

#### Panel, public accessions and repositories

The panel comprises seven isolates and ten assemblies, comprising nine haplotypes and the purged haploid assembly GBNJ3R1 from the previous study (Table 4). The two reference pathogenic isolates, GBNJ3R2 and GBGI3R1, are CIRAD data sequenced using Oxford Nanopore technology and assembled into haplotype-resolved isolates. They do not have a public accession number and are deposited with this paper. The other five originate from public repositories.

**Table 4.** Panel assemblies, species and accessions.

| **Prefix** | **Species** | **Publication** | **Accession** | **Original repository** |
|---|---|---|---|---|
| GBNJ3R2 | *G. boninense* | This article | SAMN61221515 | NCBI, BioProjects PRJNA1539916 (hap1) and PRJNA1539915 (hap2), reads PRJNA1484157 |
| GBNJ3R1 | *G. boninense* | Camus-Kulandaivelu et al. 2026 | SAMN54941916 | NCBI, BioProject PRJNA1112779 (GANBO_REF02 pseudohaplotype from the previous study) |
| GBGI3R1 | *G. boninense* | This article | SAMN61221516 | NCBI, BioProjects PRJNA1539914 (hap1) and PRJNA1539913 (hap2), reads PRJNA1484157 |
| GLL102 | *G. lingzhi* | Wang et al. 2024 | GCA_047651895.1 | NCBI |
| GLU260 | *G. lucidum* | Chen et al. 2012 | GCA_000271565.1 | NCBI |
| GSZZ02 | *G. sinense* | Zhu et al. 2015 | GCA_002760635.1 | NCBI |
| GLEUDAI | *G. leucocontextum* | Sun et al. 2022 | GCA_022813035.1 | JGI, “Ganleu1” repository, BioProject PRJNA791677 |
| GRESIN | *G. resinaceum* | No | GCA_964023155.1 | Wellcome Sanger, Darwin Tree of Life, assembly gfGanResi1.1, ENA PRJEB74567 |

For the two *G. boninense isolates*, the prefix combines the species code (GB), the isolate code (NJ3, GI3) and the assembly version (R1, R2). GBNJ3R1 is the NJ3 purged haploid assembly published in the previous study, and GBNJ3R2 is the NJ3 haplotype-resolved assembly produced for this study. The sequencing, assembly and chromosome mapping are detailed in Supplementary Texts 1.1 and 1.2.

The data from the previous study on isolate NJ3, cited as background, have been deposited under BioSample SAMN54941916, BioProjects PRJNA1415703 and PRJNA1415702 for the two haplotypes and PRJNA1112779 for the pseudohaplotype GANBO_REF02, and under GEO GSE324907 (BioProject PRJNA1438076). The Oxford Nanopore reads and RNA-seq data on infection kinetics generated here are deposited under BioProject PRJNA1484157 (SRP714096), together with the two assemblies.

#### Structural annotation

Each assembly in the panel was annotated independently (Supplementary Text 1.3). The four haplotypes of NJ3 and GI3, and GLL102, were annotated using EuGene 5.0.0 (Sallet et al. 2019), run via the EGN-EP 2.4.0 pipeline (Nextflow DSL2, ‘fungi’ domain). The transcripts are those of the isolate itself where available, i.e. the StringTie assemblies of NJ3 and GI3 and the *G. lingzhi transcripts* for GLL102. Two protein databases guide the prediction: the *G. lingzhi proteome* (Wang et al. 2024) and the reference fungal proteome supplied with EGN-EP. The other four species, *G. leucocontextum*, *G. lucidum*, *G. resinaceum* and *G. sinense*, were annotated ab initio by Helixer 0.3.5 using the ‘fungi_v0.3’ model (Holst et al. 2026). For these nine assemblies, AUGUSTUS 3.5.0 using the ‘laccaria_bicolor’ model completes the gene predictions (Stanke et al. 2006). GBNJ3R1 retains the EuGene annotation from the previous study, mapped onto its chromosomes. The BUSCO 5.6.1 completeness (Manni et al. 2021), measured using the ‘basidiomycota_odb10’ dataset (n = 1,764) across the ten assemblies, ranges from 95.0 to 98.7% for the genomes and from 93.6 to 98.7% for the proteomes of the instance.

#### Functional annotation

Functional annotation is based on two Snakemake pipelines, run on the ten proteomes.

The first, funcannotate (https://gitlab.cirad.fr/agap/cluster/snakemake/funcannotate), assigns a function to each protein. It compares the proteins against the UniProt Swiss-Prot and TrEMBL fungal databases using DIAMOND 2.1.23. It adds InterPro domains and Gene Ontology terms using InterProScan 5.59-91.0, orthologs using eggNOG-mapper 2.1.13 (eggNOG database 5.0.2) and KEGG terms using KofamScan 1.3.0.

The second, CAGE (Candidate Gene), re-implemented the method by Camus-Kulandaivelu et al. (2026), inspired by PhD research on the exploration of genomic islands in bacteria (Bocs 2004). Bocs identified pathogenicity candidate genes and grouped them into candidate regions, name pathogenicity islands. The CAGE workflow accounts for evidence from different sources for each gene. CAZymes were predicted by funannotate 1.8.17 using dbCAN profiles, and peptidases by comparison with MEROPS. PHI-base homologues are selected based on a minimum of 35% identity. The signal peptide is predicted by SignalP 6.0 and effectors by EffectorP 3.0. Keywords from the best-matching UniProt entry also indicate transport, cytochromes, transcription factors, chitinases, lipases and transposable elements.

In the graph, functional annotation is associated with the transcript (‘mRNA’), carrying the functional note, the candidate score, the partition and the co-expression module. Each piece of evidence is a link to a term in the GKG vocabulary. InterPro domains and other external identifiers are ‘dbxref’ nodes. The gene carries only its identity and position.

The database flags as a candidate any transcript that has at least one piece of evidence. The article uses a threshold of two pieces of evidence for candidate counts (Supplementary Texts 1.5 and 1.13, and Supplementary Table 1.4). Candidate regions were constructed on each assembly from genes that have at least one piece of evidence: a sequence of at least four candidate genes separated by no more than six non-candidate genes. Four types of candidates were identified: the complete candidate, the complete primary candidate, the predicted secreted effector and the gene carried by a transposable element.

#### Comparative genomics and pangenomic partitions

Pangenes are calculated upon database construction, based on orthogroups and the ‘OVERLAPS_SEGMENT’ relationship. Genes within the same orthogroup are linked when their length-weighted Jaccard index reaches 0.35. The index measures the proportion of sequence that two genes have in common on the graph: the number of bases they both cover, divided by the number of bases covered by at least one of them.

The construction of the variation graph, pangenes and variants is described in Supplementary Text 1.6, and that of transposable elements in Supplementary Text 1.4. The pangenomic partition (pg_partition) classifies a pangene according to the number of genomes that carry it: core if it is present in all, cloud if in only one, and shell if in a number in between. It is calculated at five levels: the assembly, the sample (haplotypes grouped by sample, the default level in Genomint-GKG), the organism (individual level; e.g. GBNJ3R1 and GBNJ3R2 count as a single individual/isolate NJ3), the species and the group. Here, the ‘group’ level distinguishes pathogenic isolates from others. Each level is a property: ‘pg_partition_assembly’, ‘pg_partition’, ‘pg_partition_organism’, ‘pg_partition_species’ and ‘pg_partition_group’. These properties are calculated on the pangene, on the transposable element clique (‘te_clique’) and on the graph segment (‘segment’). The assembly, organism, species and group levels are copied onto the transcript (‘mRNA’) from its pangene, and onto the transposable element copy (‘te_copy’) from its TE clique. At the sample level, the transcript carries ‘segment_partition’ rather than ‘pg_partition’, and this partition may differ from that of its pangene [to be specified: calculation method].

#### Use case method: the laccase family

The use case takes the GBNJ3R1_CTG030G00750 laccase as its starting point (Camus-Kulandaivelu et al. 2026). Its family, card, locus and the genes in its pangene were read by R8′, R10′, R12′ and R13′ (Supplementary Text 1.11). R7′ searches for laccases across the ten assemblies based on their functional annotation mentioning ‘laccase’ or the InterPro multicopper oxidase domain. A laccase was counted as induced when its log2FC was positive and its padj was less than 0.05 for at least one comparison (Supplementary Text 1.7). R7′ retained those whose gene was located within a candidate region.

Discriminant analysis between groups was performed in the GKG Explorer on the region GBNJ3R2_1_chr5_420001-520000 (100 kb) using the default similarity threshold of 80%. Both questions to the GKG Chatbot were asked in English, using the mistral-medium-3.5 model. Its responses were compared with the results of the queries.

#### Comparison of snarl alleles and variants obtained from the reference genome

The snarl alleles in the region GBNJ3R2#1#chr5:420001-520000 were converted into variants on the GBNJ3R2#1 projection assembly. The reference (REF) and alternative (ALT) alleles were reconstructed from the sequences of the graph segments, taking the reverse complement where the projection path was reversed. Each REF was verified against the genome sequence, and an anchor base was added to indels and SVs, in accordance with the VCF convention. Reference variants were obtained by aligning the other nine assemblies to the whole genome of GBNJ3R2#1 using minimap2, followed by paftools.js call -L 5000: variants are called only in alignments of at least 5 kb and in regions covered by a single alignment. Alleles from both sources were normalised by removing the prefix and suffix common to REF and ALT. Their type was standardised according to the size of the variation: SNP (1 bp), MNP (REF and ALT of the same length, greater than 1 bp), indel (< 50 bp), and SV (≥ 50 bp). For each allele, four levels of correspondence were distinguished: (i) exact, same position, REF and ALT; (ii) decomposed, an MNP covered base by base by SNPs from the same ALT, as paftools does not produce MNPs; (iii) same region, different allele, overlapping intervals on the projection; (iv) found by a single method. The nine alleles for which the sequence could not be reconstructed (missing segments) were compared by position only. Insertions absent from the reference have no position on GBNJ3R2#1. They were placed on the projection using the source and sink segments flanking them, shared with neighbouring positioned snarls. For the 14 insertions out of 674 without a positioned neighbour, the allele positioned closest in absolute coordinates on the panchromosome was used. Only insertions placed in the region were retained. Absolute coordinates alone do not allow this selection: in this region, the order of the panchromosome differs from that of GBNJ3R2#1.

#### Computing environment and reproducibility

We ran the graph construction analyses on the Meso@LR cluster (SLURM). We provided the bioinformatics tools via Apptainer containers and conda environments. The gkg_3.8.0.sif image is provided for the CAGE and GKG workflows. The control queries and the script that generates Supplementary Information 2 and 3 are hosted on GitLab, and with the GSP GKG instance v4.0.1, on BioStudies. Each release bears its own ‘build_id’, the SHA-256 (Secure Hash Algorithm 256) hash of its configuration and that of each of its input files.

### Use of artificial intelligence tools

This section follows PCI Genomics’ guidelines on artificial intelligence (authors’ guide, section 2.6), as adopted by Peer Community Journal. No AI tool is listed as an author of the article. The authors assume responsibility for the entire work. Development of Genomint-GKG, from April to August 2026. Alexis Robin and Théodore de Boisseson used code assistants to read the repository, draw up plans, write initial implementations and debug. Initially, they used Antigravity (Google, version 1 then 2.0) with Gemini 3 Pro and subsequently Gemini 3.1 Pro. Quotas and a limited understanding of the repository led them to switch to Pi, a terminal-based agent, using MiniMax M2.5 followed by Kimi K2.6. Towards the end of the placement, they used Oh My Pi, which links models to the repository, the terminal and verification tools, with GPT-5.6 Luna and Sol (OpenAI, via Codex) and Gemini 3.1 Pro. Every change went through a review of the diff, testing and a merge request approved by a human. Michel Gomes used Antigravity with Gemini 3 Pro, then Pi, then Oh My Pi with Claude Opus 4.7 and 4.8 (Anthropic) to set up the GKG’s workflow. Stéphanie Bocs used Claude Code with Opus 5.5 (Anthropic) to track work items in GitLab, to help restructure the French manuscript, to manage change tracking using validation scripts, and to prepare style and glossary files for DeepL. The translation from French to English was carried out using DeepL. We proofread all these outputs to eliminate errors, plagiarism and fabrications. Each reported value was recalculated via a query or a submitted script. No figures were generated by AI. The figures were plotted using matplotlib based on data from GSP-GKG, or are screenshots from Genomint-GKG. The Genomint-GKG conversational assistant forms part of the resource described. For the responses shown in the use case, it relied on the mistral-medium-3.5 model, called via the Mistral AI API.

## Acknowledgements

We thank Alexia Gomez, who prepared and sequenced the material from isolates NJ3 and GI3; the GeT-PlaGe platform (Genotoul, INRAE Toulouse) for the Oxford Nanopore sequencing. This work was supported by ISDM@Meso-Platform (University of Montpellier), CIRAD, and the bioinformatics group of UMR AGAP Institute, a member of the IFB–South Green platform.

## Author contributions

Michel Gomes, Théodore de Boisseson and Alexis Robin developed Genomint-GKG during their university training under the supervision of Maxime Ryckewaert, Alice Boizet, Letizia Camus-Kulandaivelu, Frédéric Breton, Maxime Mercière and Stéphanie Bocs. Michel Gomes developed the GSP-GKG construction pipeline. With Christophe Klopp, he assembled the genomes; with S. Bocs and L. Camus-Kulandaivelu, he annotated them; and with L. Camus-Kulandaivelu, he developed the CAGE pipeline for screening candidate genes. Alexandre Vaillant and Frédéric Breton produced and sequenced the material from the NJ3 and GI3 isolates. Johann Confais, Mariène Wan and Nicolas Francillonne (URGI, INRAE) annotated the transposable elements using REPET and PanREPET. All the authors reviewed and approved the manuscript.

## Data, scripts, code, and supplementary information availability

GBNJ3R2 and GBGI3R1 assemblies: BioSamples SAMN61221515 and SAMN61221516, BioProjects PRJNA1539913 to PRJNA1539916 (whole-genome shotgun sequencing, WGS: JCFWPL000000000 to JCFWPO000000000). The Oxford Nanopore reads and RNA-seq data from the infection kinetics experiment are part of BioProject PRJNA1484157 (SRP714096), currently under embargo. Data from the previous study on NJ3: BioSample SAMN54941916, BioProject PRJNA1112779, GEO GSE324907 and Genome Hub ganoderma-genome-hub.southgreen.fr. Accessions for the five public genomes: see Materials and methods, “Panel, public accessions and repositories”.

Code hosted on gitlab.cirad.fr:

- GSP-GKG construction pipeline: agap/bioinformatics/fungi/michelgomes/gkg_pipeline, tag v4.0.1
- GKG schema definition: agap/bioinformatics/fungi/mbad2, directory Volet3_GFA2NEO/DB_schema
- Genomint-GKG application: agap/bioinformatics/fungi/stages_2026/genomint, whose continuous integration publishes service images to the GitLab registry
- analyses from the previous study: agap/bioinformatics/fungi/ganoseq.

We deposited the GSP-GKG reference instance (build gspgkg-v4.0.1-20261214) and its build inputs on BioStudies under accession S-BSST3615 (https://www.ebi.ac.uk/biostudies/studies/S-BSST3615). The repository contains five folders: 01_neo4j_import (Neo4j import files, manifests and configuration), 02_assemblies_and_annotations (assemblies and annotations), 03_variation_graph_and_variants (variation graphs and variants), 04_analyses (analyses) and 06_supplementary_data (Supplementary Information 2 and 3). The native Neo4j dump (folder 05) has not been uploaded: the database is reconstructed from 01_neo4j_import. Supplementary Information 1 accompanies the preprint. Queries from Supplementary Text 1.11 and the script that generates Supplementary Information 2 and 3 from this instance: GitLab repository agap/bioinformatics/fungi/mbad2, directory Querying_an_annotated_super-pangenome_as_a_knowledge_graph (Gomes et al. 2026).

## Supplementary Information

Supplementary information will be available in the next submitted bioRxiv version. Supplementary Information 1 forms a separate document. Supplementary Texts 1.1 to 1.7 describe the generation of the data for this study, from the sequencing of NJ3 and GI3 to gene expression. Supplementary Texts 1.8 to 1.15 detail the GKG schema module by module, the metanode, the Genomint-GKG application, control queries, use case terms, the composition of the GSP-GKG, abbreviations and a step-by-step guide to the use case. Supplementary Information 2 (candidate regions) and 3 (gene partition cross-referenced with the pangene partition) are CSV files. The section “Data, scripts, code, and supplementary information availability” indicates where to find them, along with the queries from Supplementary Text 1.11 and the script that generates Supplementary Information 2 and 3. Supplementary Figure 1.16A and Supplementary Table 1.16B compare, for the use case, the types of variations, harmonised according to their size, of the snarl alleles, projected onto GBNJ3R2#1 from the pangenomic graph, and the variants obtained using paftools on the GBNJ3R2#1 reference genome.

